# RhoBAST-ID enables proximity labeling using a genetically encoded light-up aptamer

**DOI:** 10.64898/2026.11.29.770059

**Authors:** Dhrisya Sathyan, Niklas Koch, Xiao-Xiao Chen, Jule Anna Caroline Stevens, Murat Sunbul

## Abstract

Fluorescence light-up aptamers (FLAPs) are genetically encoded RNA tags that enhance the fluorescence of bound dyes, revealing RNA localization and dynamics in living cells. Here, we repurposed RhoBAST, a tetramethylrhodamine (TMR)-binding FLAP, to develop RhoBAST-ID for RNA-centric proximity labeling. To this end, we conjugated TMR to the photosensitizer Thio12 to create a heterobivalent probe that exploits avidity by engaging both binding sites of dimeric RhoBAST (biRhoBAST). TMR–Thio12 binds biRhoBAST with an apparent *K*_D_ of 980 pM. In the unbound probe, the two chromophores form an intramolecular hetero H-dimer that suppresses fluorescence and singlet oxygen generation. Binding to biRhoBAST disrupts the H-dimer, increasing the rate of singlet oxygen generation 58-fold under illumination and enabling biotinylation of nearby proteins. RhoBAST-ID thus requires no auxiliary RNA-binding proteins or labeling enzymes such as APEX2 or BioID. We next mapped the proximal proteome of NEAT1-1, the short isoform of the long non-coding RNA NEAT1, recovering established NEAT1-associated proteins and identifying additional candidates. Super-resolution microscopy confirmed that two candidates localized near NEAT1-1 foci. Overall, exchanging ligands on the same biRhoBAST tag provides two complementary approaches to studying RNA function: visualizing a transcript in living cells and mapping its protein environment by photoproximity labeling.

## Introduction

The spatiotemporal organization of biomolecules underlies virtually every cellular process. Understanding molecular function therefore requires not only determining where biomolecules reside within cells but also identifying the interaction networks they establish within their native cellular environment. For proteins, these complementary questions can now be addressed using advanced genetically encoded technologies. Fluorescent proteins revolutionized cell biology by enabling direct visualization of protein localization and dynamics in living cells^1^, whereas genetically encoded proximity labeling enzymes such as BioID^2^, TurboID^3^ and APEX^4^ have enabled systematic mapping of protein molecular environments. In comparison, although genetically encoded RNA imaging technologies^5^ have matured considerably over the past two decades, comparable approaches for systematically probing RNA-associated molecular interactions remain much less developed ^6^.

Early genetically encoded RNA imaging approaches relied on RNA-binding proteins, exemplified by the MS2-MCP system^7^, but required bulky fluorescent protein fusions and repetitive RNA stem loops that can perturb native RNA biology^8, 9^. The subsequent development of fluorescence light-up aptamers (FLAPs), including pioneering platforms such as Spinach^10^, Mango^11^, and Pepper^12^, introduced a conceptually distinct strategy based on genetically encoded RNA motifs that selectively bind and activate non-fluorescent small-molecule fluorophores. Compared with protein-based imaging systems, FLAPs offer several attractive features, including their small size, minimal perturbation of the target RNA and high fluorogenicity. Moreover, the spectral and photophysical properties of FLAPs can be tailored through fluorophore engineering^12–15^. This flexibility reflects the modular architecture of FLAPs, in which the RNA aptamer provides molecular recognition and its small-molecule ligand contributes the desired optical properties. Ligand modification can therefore change the properties of the aptamer–ligand complex while preserving the RNA tag. Together, advances in aptamer design and fluorophore chemistry have expanded RNA imaging capabilities, as illustrated by our development of RhoBAST^16^, its tandem-dimer variant biRhoBAST^17^, SiRA^18^ and SiRiuS^19^ for applications including super-resolution microscopy^16, 19, 20^ and single-molecule tracking^17^. These advances raise a broader question: can the modularity of FLAPs be exploited to extend their capabilities beyond imaging to probing RNA-associated molecular environments?

Current live-cell approaches for mapping these environments generally rely on engineered RNA-binding proteins to recruit proximity labeling enzymes to a target RNA. For example, MS2-MCP has been used to recruit BioID^21^ or APEX2^22^ to tagged RNAs, whereas BoxB-λN has been used to recruit BASU^23^. Programmable CRISPR–Cas systems such as dCas13 have also been fused to APEX2^22^ or biotin ligases^24^ to target endogenous RNAs. These approaches require auxiliary protein effectors, which can introduce background labeling from unbound enzymes and perturb RNA biology through steric interference or protein overexpression. APEX-mediated labeling additionally requires exogenous hydrogen peroxide, which can perturb cellular physiology. Hybridization-based methods such as HyPro^25, 26^ and O-MAP^27^ instead recruit peroxidases to endogenous RNAs in fixed cells, whereas the recently reported POCA approach^28^ uses photosensitizers for hybridization-directed proximity labeling. Despite these advances, a proximity labeling platform requiring RNA as its only genetically encoded component has remained unavailable.

Here, we introduce RhoBAST-ID, an RNA-centric proximity labeling platform created by redesigning the cognate small-molecule ligand of the established biRhoBAST imaging system^17^. We engineered an activatable heterobivalent probe combining a fluorophore and a photosensitizer, with strongly suppressed fluorescence and singlet oxygen generation in its unbound state. Binding to biRhoBAST restores both activities, enabling light-triggered labeling of nearby proteins. By selecting the appropriate ligand, the same genetically encoded RNA construct can support live-cell imaging or proximity labeling, without requiring auxiliary RNA-binding proteins or labeling enzymes. We demonstrate the utility of RhoBAST-ID by mapping the proximal proteome of the poorly characterized short isoform of the long non-coding RNA NEAT1 (NEAT1-1).

## Results

### Conceptual design of RhoBAST-ID

Rather than developing a new photosensitizer-binding RNA aptamer through *in vitro* selection, we sought to repurpose the previously established biRhoBAST RNA imaging platform^17^ into an all-RNA genetically encoded proximity labeling technology. This strategy was motivated by several favorable properties of RhoBAST. The aptamer exhibits broad substrate promiscuity towards rhodamine-derived fluorophores^14, 20^, providing considerable chemical freedom for ligand engineering. It folds efficiently in mammalian cells, can be genetically fused to diverse RNAs without altering their localization or stability, and enables super-resolution RNA imaging with monomeric tetramethylrhodamine (TMR)-based probes^16, 20^. These characteristics make biRhoBAST an attractive genetically encoded scaffold for engineering new molecular functions without modifying the RNA itself.

Our previous development of biRhoBAST established an RNA scaffold that binds the homodimer ligand TMR_2_ with picomolar affinity^17^, providing an ideal foundation for heterodimer ligand design. We reasoned that this molecular architecture could be extended by converting the homodimer ligand into a heterodimer ligand in which one TMR fluorophore is replaced by a TMR-like photosensitizer (PS), while the second TMR serves as a high-affinity anchoring moiety for biRhoBAST. Such a design would preserve the exceptional affinity and specificity of the original imaging platform while introducing an entirely new biochemical function into the same genetically encoded RNA scaffold. Furthermore, the avidity-driven strong interaction between biRhoBAST and the heterodimer probe enables efficient RNA labeling at low probe concentrations, thereby minimizing nonspecific oxidation caused by the unbound probe. Consequently, the same RNA construct could be repurposed for either live-cell RNA imaging and/or RNA interactome mapping simply by exchanging the cognate ligand, without additional genetic engineering or generation of new cell lines (**Fig. 1**).

**Figure 1.**
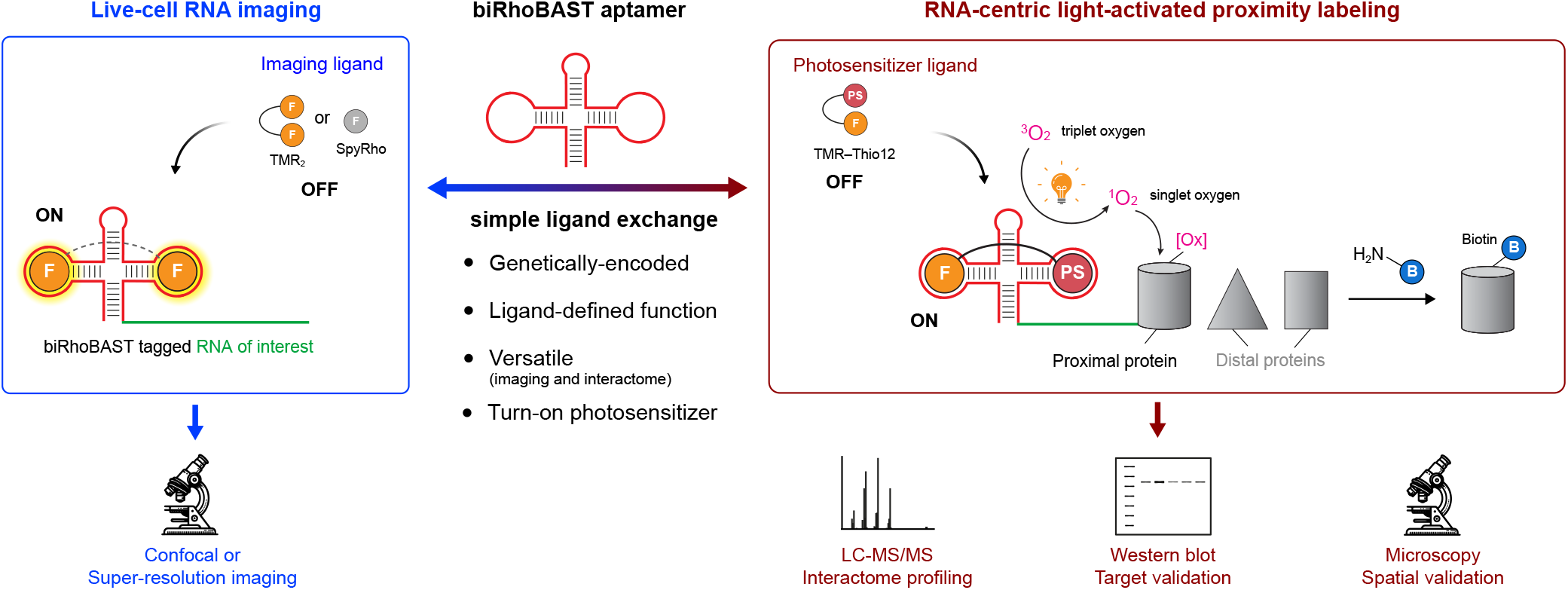
Principle of RhoBAST-ID. The same biRhoBAST-tagged RNA supports live-cell fluorescence imaging with SpyRho or TMR_2_ (left), or RNA-centric proximity labeling with TMR–Thio12 (right). Aptamer binding activates the photosensitizer, enabling singlet oxygen (^1^O_2_) generation under visible-light irradiation and oxidation of nearby proteins. Biotin-aniline captures the oxidized proteins, enabling analysis by quantitative mass spectrometry, streptavidin blotting or fluorescence microscopy. F, fluorophore; PS, photosensitizer; B, biotin.

Binding of the heterodimer ligand (TMR–PS) to biRhoBAST positions the photosensitizer directly at the RNA of interest, where visible light illumination induces the generation of singlet oxygen. Because singlet oxygen has a microsecond lifetime (τ ≈ 3.5 µs in water^29^) and a correspondingly limited diffusion distance in biological environments^30^, oxidation is confined to biomolecules located in the immediate vicinity of the target RNA. The resulting oxidized amino acid side chains are subsequently captured by a biotinylated nucleophile^31^, enabling selective biotinylation of RNA-proximal proteins. Following streptavidin enrichment, these proteins can be identified by quantitative mass spectrometry, thereby mapping the RNA-proximal proteome (**Fig. 1**).

### Engineering an activatable photosensitizer for RhoBAST-ID

The central challenge in developing RhoBAST-ID was to engineer a photosensitizer with low activity in solution that efficiently generates singlet oxygen upon binding to biRhoBAST (**Fig. 2a**). We selected ATTO Thio12^32^ (hereafter Thio12), a commercially available sulfur-containing xanthene dye that generates singlet oxygen under visible-light irradiation and closely resembles TMR, making it a promising candidate for recognition by RhoBAST (**Fig. 2b,c**). We therefore examined its RNA-binding affinity and whether aptamer binding activates its photosensitizing activity. Thio12 bound RhoBAST with a *K*_D_ of 845 nM, approximately 70-fold weaker than TMR (*K*_D_ = 12 nM^20^; **Supplementary Fig. 1, Supplementary Table 1**). However, complex formation decreased singlet oxygen generation 2.5-fold rather than enhancing it (**Supplementary Fig. 2**), indicating that Thio12 alone was unsuitable as an activatable photosensitizer for RhoBAST-ID.

**Figure 2.**
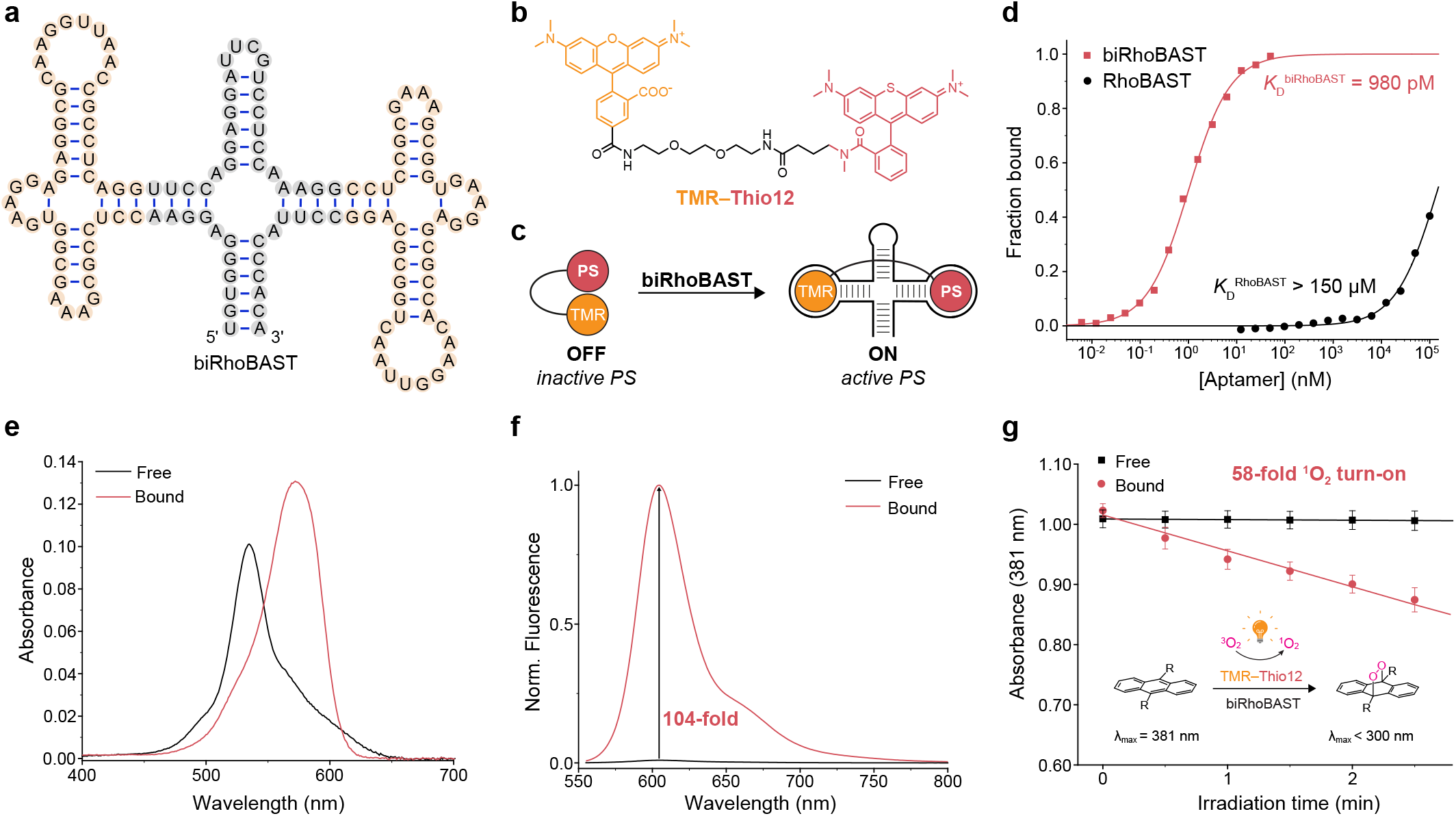
Development and characterization of the activatable photosensitizer TMR–Thio12. **a,** Predicted secondary structure of biRhoBAST containing two synonymous aptamer units. **b,** Chemical structure of TMR–Thio12. **c,** Proposed activation mechanism: biRhoBAST binding disrupts the intramolecular hetero H-dimer, restoring fluorescence and photosensitizing activity. PS, photosensitizer. **d,** Binding curves of TMR–Thio12 with biRhoBAST (red; *K*_D_ = 980 pM) and monomeric RhoBAST (black; *K*_D_ >150 µM), measured using 80 pM and 50 nM probe, respectively, in 1× ASBT. **e,f,** Absorption (**e**) and fluorescence emission (**f**) spectra of free (black) and biRhoBAST-bound (red) TMR–Thio12, showing a 104-fold fluorescence enhancement upon binding. **g,** Singlet oxygen generation monitored by the decrease in ABDA absorbance at 381 nm during 564-nm irradiation. The ratio of fitted slopes indicates a 58-fold enhancement upon biRhoBAST binding. Measurements in **e–g** used 2 µM TMR–Thio12 with or without 2 µM biRhoBAST in 1× ASB. Data represent mean ± s.d. of three independent measurements.

To overcome these limitations, we synthesized the heterodimer probe TMR–Thio12 (**Fig. 2b**). We anticipated that bivalent binding to biRhoBAST would be substantially enhanced through avidity, while the short linker between TMR and Thio12 would favor intramolecular hetero H-dimer formation^33^. The free probe was therefore expected to exhibit strongly suppressed photochemical activity, whereas binding of both chromophores to the two RhoBAST binding pockets would disrupt the H-dimer and restore singlet oxygen generation (**Fig. 2c**).

To assess the contribution of bivalent binding, we compared the interaction of TMR–Thio12 with biRhoBAST and monomeric RhoBAST. TMR–Thio12 bound biRhoBAST with a *K*_D_ of 980 pM (**Fig. 2d**), whereas its *K*_D_ for monomeric RhoBAST exceeded 150 µM, corresponding to an avidity enhancement of more than 150,000-fold. This subnanomolar *K*_D_ was also approximately 860-fold lower than that of Thio12 binding to RhoBAST and 17-fold lower than that of TMR-NHBoc binding to RhoBAST (**Supplementary Fig. 1, Supplementary Table 1**). Together, these results support a model in which both chromophores engage the two RhoBAST binding pockets, enabling avidity-driven conversion of a weakly binding photosensitizer into a tightly binding RNA-targeting probe.

Next, we investigated whether the heterodimer probe exhibits the expected photophysical properties. Free TMR–Thio12 showed an absorption maximum at approximately 535 nm, blue-shifted by 18 nm and 46 nm relative to TMR-NHBoc and Thio12, respectively, consistent with H-dimer formation^33^ (**Fig. 2e, Supplementary Table 1**). Upon binding to biRhoBAST, this band was replaced by an absorption band at approximately 572 nm, characteristic of the unstacked chromophores and supporting disruption of the hetero H-dimer. Consistent with this mechanism, the free probe exhibited only weak fluorescence, whereas biRhoBAST binding produced a 104-fold fluorescence enhancement with an emission maximum at 605 nm (**Fig. 2f**).

Finally, we investigated whether disruption of the hetero H-dimer restores the photosensitizing activity of Thio12. Singlet oxygen generation was assessed by monitoring the decrease in absorbance of anthracene-9,10-bis(methylene)dimalonic acid (ABDA) upon reaction with singlet oxygen^34^. Under identical irradiation conditions, biRhoBAST binding increased the rate of ABDA oxidation 58-fold, as determined from the slopes of the absorbance traces (**Fig. 2g**). These results demonstrate that aptamer binding converts the weakly active TMR–Thio12 probe into an efficient source of singlet oxygen, validating the central design principle of RhoBAST-ID.

### RhoBAST-ID enables singlet oxygen-mediated protein oxidation and capture

Having established that TMR–Thio12 functions as an activatable photosensitizer, we next examined whether this activity could be coupled to protein biotinylation. Previous studies have shown that singlet oxygen preferentially oxidizes electron-rich amino acid residues^35^, particularly histidine, whose oxidation products readily react with aromatic amines such as biotin-aniline^36^. To test this chemistry, we developed an *in vitro* assay using maltose-binding protein (MBP) as a model substrate. Samples containing MBP, biRhoBAST, TMR–Thio12 and biotin-aniline were irradiated with a 565-nm LED, and protein biotinylation was detected by streptavidin blotting (**Fig. 3a**). Robust labeling was observed only when biRhoBAST, TMR–Thio12, biotin-aniline and light were all present; omission of any individual component markedly reduced labeling (**Fig. 3b,c**). These results support aptamer- and light-dependent protein biotinylation.

**Figure 3.**
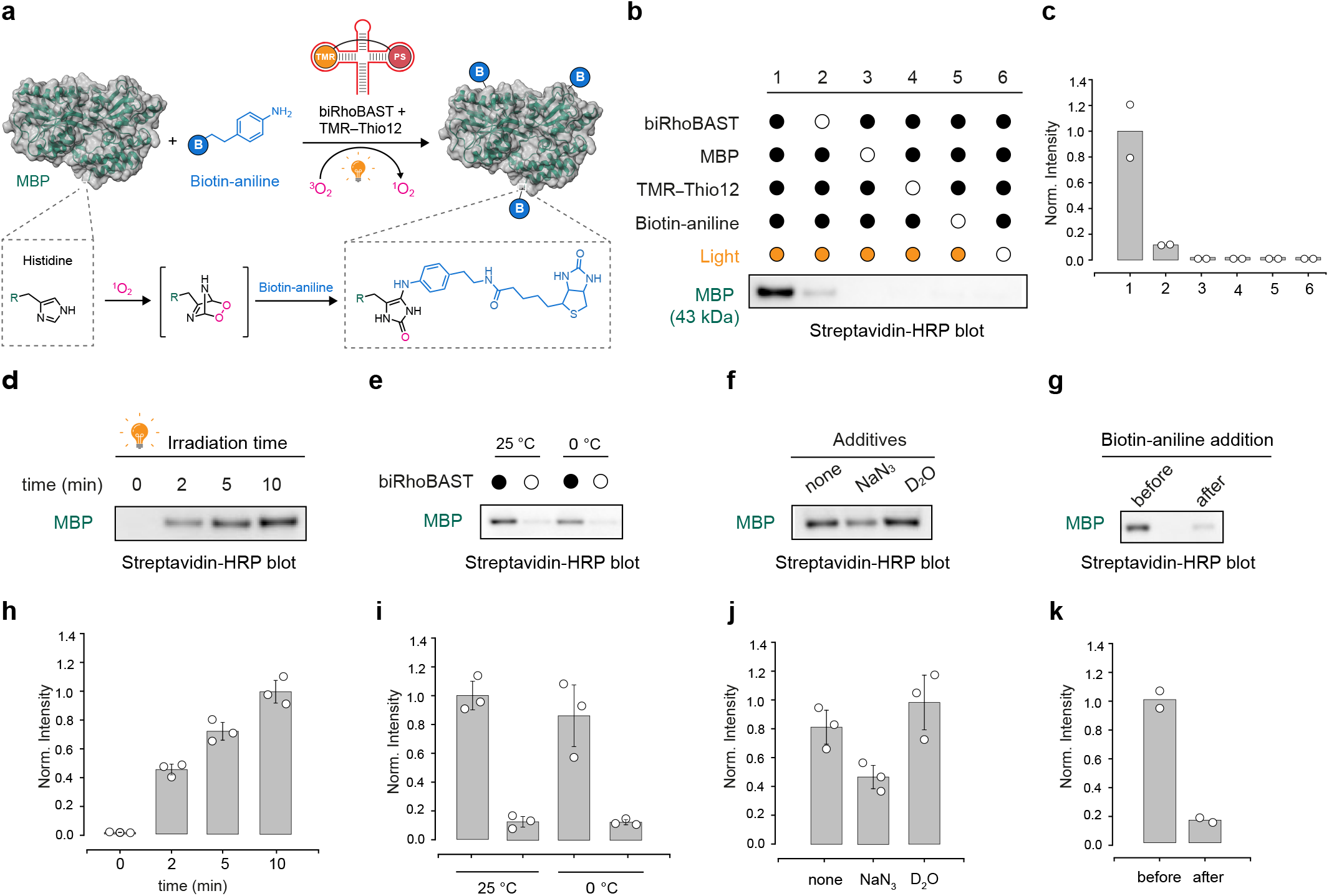
In vitro characterization of RhoBAST-ID-mediated protein labeling. **a,** Schematic of singlet oxygen-mediated oxidation of maltose-binding protein (MBP) and capture by biotin-aniline, with the proposed histidine reaction pathway shown below. **b,c,** Streptavidin blot (**b**) and quantification (**c**) of MBP labeling with the indicated components omitted. Samples were irradiated using a 565-nm LED (1.2 mW/cm²) for 5 min. **d–g,** Streptavidin blots showing the effects of irradiation time (**d**), temperature (**e**), sodium azide or D₂O (**f**), and addition of biotin-aniline before or after irradiation (**g**). **h–k,** Quantification of **d–g**, respectively. Bars represent means of two independent experiments in **c,k** and mean ± s.d. of three independent experiments in **h–j**. Points represent individual experiments. Band intensities were normalized to the maximum intensity within each experiment, set to 1.

We then examined how irradiation conditions affected labeling efficiency. Longer illumination increased protein biotinylation (**Fig. 3d,h**), whereas irradiation at 25 °C and 0 °C yielded similar labeling levels (**Fig. 3e,i**). Subsequent experiments were therefore performed at 25 °C. To assess whether protein labeling is mediated by singlet oxygen, we added sodium azide, a well-known singlet oxygen quencher, and observed reduced protein labeling. Conversely, performing the reaction in 75% (v/v) D_2_O, which prolongs the lifetime of singlet oxygen, modestly increased labeling (**Fig. 3f, j**). These observations suggest that protein biotinylation is mediated by singlet oxygen. Finally, we investigated whether biotin-aniline needed to be present during irradiation for efficient capture. Adding biotin-aniline only after illumination markedly reduced labeling compared with addition before irradiation (**Fig. 3g,k**), suggesting that efficient capture requires its availability as reactive oxidation products form. Together, these experiments establish that RhoBAST-ID enables light-triggered protein oxidation and capture by biotin-aniline, providing the biochemical foundation for RNA-targeted proximity labeling in cells.

### RhoBAST-ID enables spatially resolved proximity labeling in mammalian cells

Having established the photochemical basis of RhoBAST-ID *in vitro*, we next examined whether it enables RNA-directed protein labeling in mammalian cells. We selected GAPDH mRNA to test whether the labeling pattern follows changes in target RNA localization. Under basal conditions, GAPDH mRNA is diffusely distributed throughout the cytoplasm, whereas sodium arsenite treatment induces its relocalization into stress granules^17^. RNA-directed labeling should therefore produce a corresponding change in the spatial distribution of biotinylated proteins.

We used a reporter containing eight copies of biRhoBAST inserted into the 3‘ untranslated region of GAPDH mRNA (**Fig. 4a**). Live-cell imaging with SpyRho^20^ revealed the expected diffuse cytoplasmic distribution under unstressed conditions (**Fig. 4c**). Following sodium arsenite treatment, the reporter accumulated in cytoplasmic puncta that colocalized with the stress granule marker G3BP1^37^, confirming its recruitment to stress granules (**Fig. 4b,c**).

**Figure 4.**
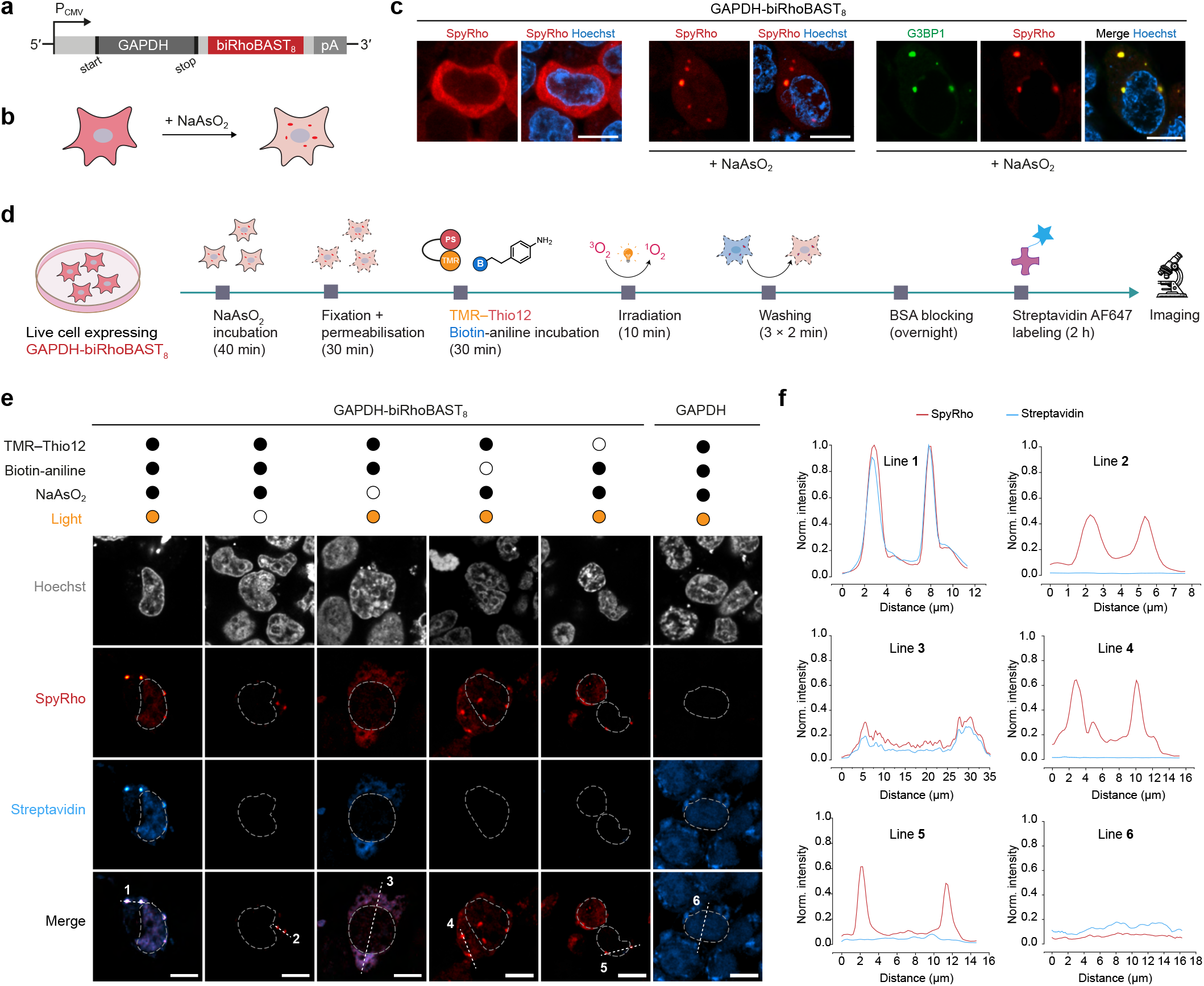
Fluorescence microscopy validation of RhoBAST-ID proximity labeling in mammalian cells. **a,** GAPDH reporter containing eight biRhoBAST tags in its 3‘ untranslated region (GAPDH–biRhoBAST_8_). **b,** Schematic of sodium arsenite-induced recruitment of the reporter to stress granules. **c,** Live-cell confocal imaging with SpyRho before and after arsenite treatment, and colocalization with co-expressed GFP–G3BP1 following treatment. **d,** RhoBAST-ID workflow. Cells were treated with 0.5 mM sodium arsenite, fixed and permeabilized, and incubated with 50 nM TMR–Thio12 and 1 mM biotin-aniline before irradiation at 565 nm for 10 min. **e,** Confocal images of tagged or untagged GAPDH-expressing cells under the indicated conditions, including unstressed cells and controls omitting light, TMR–Thio12 or biotin-aniline. RNA and biotinylated proteins were visualized with SpyRho and Alexa Fluor 647-conjugated streptavidin, respectively; nuclei were stained with Hoechst. Images in **e** were acquired and displayed using identical settings for each channel across conditions. **f,** Normalized fluorescence intensity profiles along lines 1–6 in **e** for SpyRho (red) and streptavidin (blue). SpyRho and streptavidin intensity profiles were normalized separately to their respective maximum intensities in line 1, with each reference maximum set to 1. Images are representative of three independent experiments. Scale bars, 10 µm.

To determine whether TMR–Thio12 could access intracellular biRhoBAST, we compared its labeling of the reporter in living and fixed cells. While SpyRho readily visualized the tagged RNA in living cells (**Supplementary Fig. 3a**), TMR–Thio12 produced no detectable biRhoBAST-dependent fluorescence (**Supplementary Fig. 3b**). After fixation and permeabilization, however, TMR–Thio12 efficiently labeled biRhoBAST (**Supplementary Fig. 3c**), suggesting its limited permeability. Thefore, subsequent proximity labeling experiments were performed in fixed and permeabilized cells.

Next, we applied RhoBAST-ID to cells expressing either biRhoBAST-tagged or untagged GAPDH mRNA under unstressed or arsenite-treated conditions (**Fig. 4d**). Cells were fixed and permeabilized, incubated with TMR–Thio12 and biotin-aniline, and irradiated with a 565-nm LED. Labeling was performed without removing unbound TMR–Thio12, which remained present throughout the reaction. Biotinylated proteins were then visualized using streptavidin–Alexa647, and the tagged RNA was detected with SpyRho. In unstressed cells, the streptavidin signal showed a diffuse cytoplasmic distribution that mirrored the RNA signal. In arsenite-treated cells, both signals were concentrated in stress granules. Omitting irradiation, biotin-aniline or TMR–Thio12, or using the untagged reporter, markedly reduced localized protein labeling. These controls support the dependence of intracellular biotinylation on light, the labeling reagents and biRhoBAST-mediated probe recruitment (**Fig. 4e**). Fluorescence intensity profiles along six representative lines further illustrated the spatial correspondence between the RNA and biotinylation signals (**Fig. 4f**). Streptavidin blotting independently confirmed protein biotinylation in cells expressing biRhoBAST-tagged GAPDH (**Supplementary Fig. 4**). Together, these results show that RhoBAST-ID produces labeling patterns that reflect the cellular distribution of the target RNA, supporting its application to enrichment and proteomic identification of RNA-proximal proteins.

### RhoBAST-ID maps the proximal proteome of the short NEAT1 isoform

We next applied RhoBAST-ID to map proteins proximal to the short isoform of the long non-coding RNA NEAT1 (NEAT1-1) (**Fig. 5**). While the long isoform NEAT1-2 serves as the architectural scaffold of paraspeckles^38^, the biological function of NEAT1-1 remains less understood^39, 40^. Although dispensable for paraspeckle assembly, NEAT1-1 accumulates in distinct nuclear bodies termed microspeckles that persist in the absence of NEAT1-2, suggesting functions beyond the canonical paraspeckle compartment^39^. NEAT1-1 also occupies paraspeckles and the surrounding nucleoplasm, placing it within multiple nuclear molecular environments (**Fig. 5a**) ^39, 40, 41^. Its biological relevance is further supported by evidence that NEAT1-1 overexpression promotes neuroblastoma cell proliferation, whereas shifting expression toward NEAT1-2 reduces cell viability^42^. However, the shared 5‘ sequence of the two isoforms complicates efforts to distinguish their localization and molecular associations using sequence-directed probes^39, 40^. These observations motivated us to use a genetically tagged NEAT1-1 reporter to investigate its proximal protein environment without requiring depletion of NEAT1-2.

**Figure 5.**
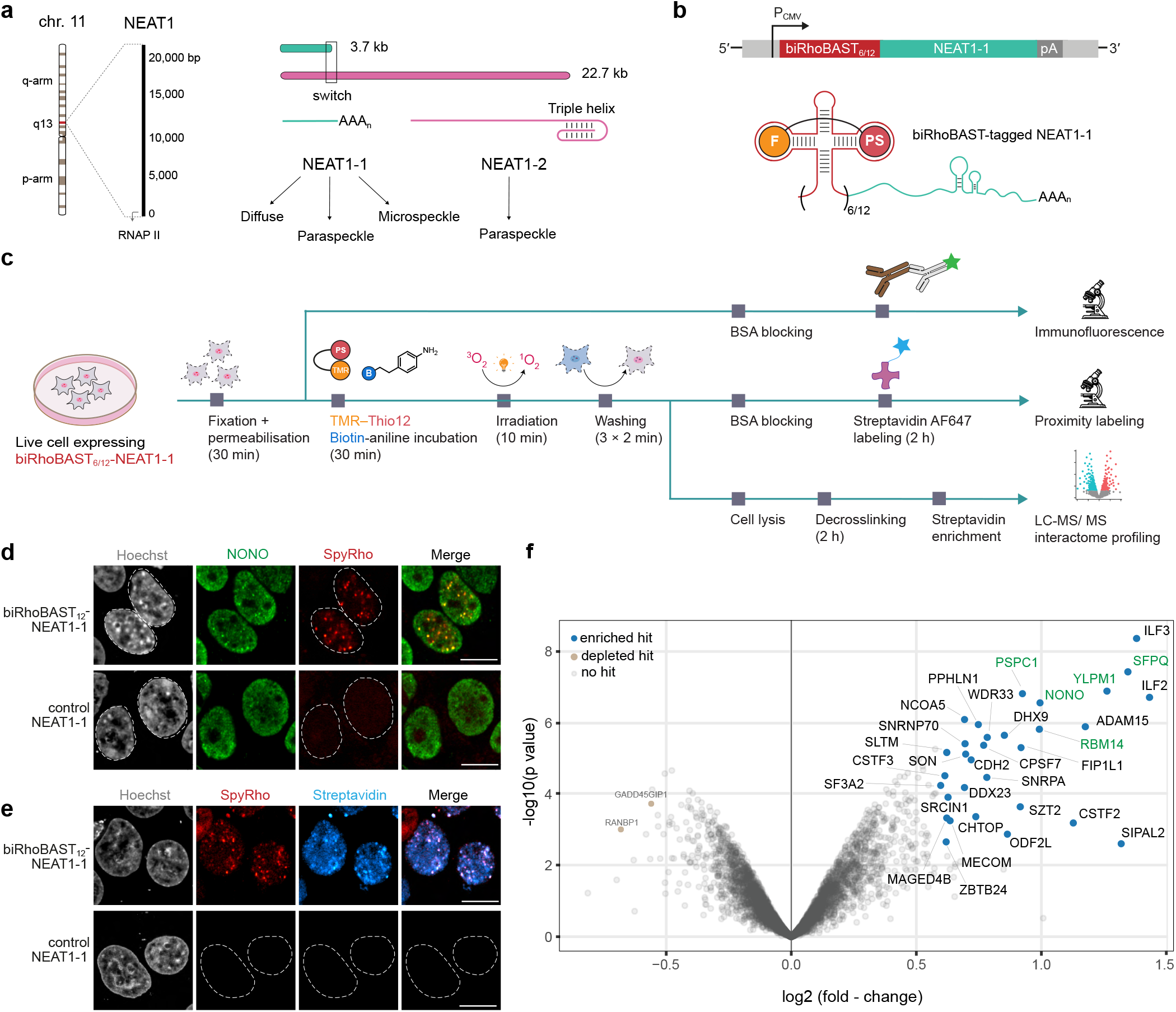
RhoBAST-ID mapping of the NEAT1-1 proximal proteome. **a,** Schematic of the human NEAT1 locus, alternative processing of NEAT1-1 (green) and NEAT1-2 (pink), and their nuclear localization. **b,** Reporter constructs containing six or twelve biRhoBAST copies upstream of NEAT1-1. **c,** Workflow for immunofluorescence imaging, visualization of proximity labeling and proteomic analysis. **d,** Confocal imaging of cells expressing biRhoBAST_12_–NEAT1-1 or untagged NEAT1-1, showing SpyRho fluorescence and immunofluorescence staining of endogenous NONO. **e,** Confocal imaging following RhoBAST-ID labeling in the same reporter and control conditions. Biotinylated proteins were detected with Alexa Fluor 647-conjugated streptavidin and tagged RNA with SpyRho. Nuclei in **d,e** were stained with Hoechst. Images are representative of three independent experiments. Scale bars, 10 µm. **f,** Volcano plot comparing biRhoBAST_12_–NEAT1-1 with the untagged control (three biological replicates per condition). Each point represents one quantified protein. Enriched proteins (blue; 31) and depleted proteins (brown; 2) met a limma-adjusted FDR ≤0.05 and log_2_(fold change) ≥log_2_(1.5) or ≤−log_2_(1.5), respectively; remaining proteins are gray.

We generated reporters containing either six or twelve copies of biRhoBAST immediately upstream of NEAT1-1 (**Fig. 5b**). Live-cell imaging with SpyRho revealed punctate nuclear localization of both reporters, with the twelve-copy reporter appearing brighter (**Supplementary Fig. 5**). Cells expressing untagged NEAT1-1 displayed negligible nuclear fluorescence, although some cytoplasmic SpyRho background was observed. Consistent with previous observations^38^, the tagged reporters colocalized with the paraspeckle markers NONO and PSPC1 (**Fig. 5c-d, Supplementary Fig. 6**), but showed no detectable overlap with the Cajal body marker coilin, whose immunofluorescence staining served as a negative control (**Supplementary Fig. 6**). In untagged control cells, SpyRho was not enriched at NONO- or PSPC1-positive foci, supporting tag-dependent RNA detection under the immunofluorescence conditions used.

Following RhoBAST-ID labeling, streptavidin–Alexa647 revealed discrete nuclear puncta that closely overlapped with SpyRho-labeled NEAT1-1 foci. Corresponding punctate enrichment was not detected in cells expressing untagged NEAT1-1 (**Fig. 5e, Supplementary Fig. 7**). These observations support biRhoBAST-dependent protein biotinylation near the tagged RNA.

To obtain sufficient material for proteomic analysis, we required an illumination setup covering a larger culture area while cells remained attached to the dish. We therefore evaluated a commercially available 590-nm LED spotlight that provided broader illumination than our 565-nm setup and whose emission overlaps with the absorption band of biRhoBAST-bound TMR–Thio12. Both wavelengths supported proximity labeling (**Supplementary Fig. 8**). Streptavidin blotting further confirmed protein biotinylation in cells expressing biRhoBAST-tagged NEAT1-1 (**Supplementary Fig. 9**).

Following RhoBAST-ID labeling in cells expressing NEAT1-1 tagged with six or twelve biRhoBAST copies, or untagged NEAT1-1 as a control, biotinylated proteins were enriched by streptavidin affinity purification and analyzed by quantitative LC–MS/MS. Among 4,915 quantified proteins, 29 were enriched with the 6× biRhoBAST reporter and 31 with the 12× reporter relative to the untagged control (limma-adjusted FDR ≤ 0.05; fold change ≥ 1.5). Twenty-one proteins met these criteria in both comparisons, including the established NEAT1-associated proteins NONO, SFPQ, PSPC1 and RBM14^38^ (**Fig. 5f, Supplementary Fig. 10, Supplementary Fig. 11**). The combined set of 39 enriched proteins—21 shared proteins, 8 meeting the criteria only in the 6× comparison and 10 meeting the criteria only in the 12× comparison—was used for the functional analyses in **Fig. 6**.

**Figure 6.**
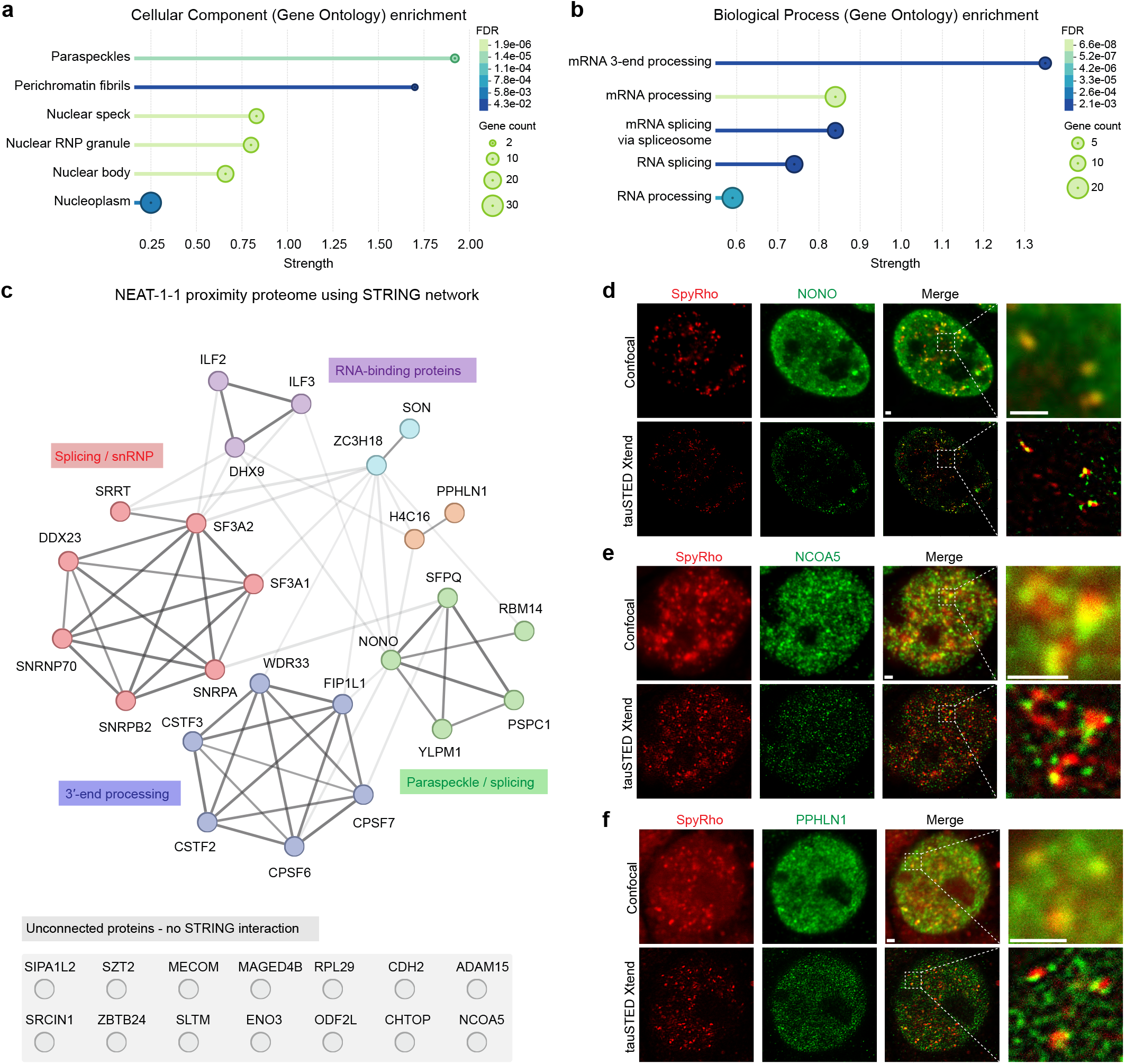
Functional organization of the NEAT1-1 proximal proteome and spatial assessment of candidate proteins. **a,b,** STRING Gene Ontology enrichment analysis of the 39 proteins enriched with the 6× or 12× biRhoBAST-tagged NEAT1-1 reporter relative to the untagged control, showing Cellular Component (**a**) and Biological Process (**b**) terms. Terms are ranked by enrichment strength; circle size indicates protein count and color indicates false discovery rate (FDR). **c,** STRING physical interaction network generated using experimental and curated database evidence (confidence score ≥0.7), with node colors indicating MCL clusters (inflation parameter 4). Edge thickness indicates interaction confidence; lighter edges connect different clusters. Proteins without connections under these settings are shown below. **d–f,** Confocal and fluorescence lifetime-assisted STED imaging of biRhoBAST-tagged NEAT1-1 (SpyRho, red) and immunofluorescence staining of NONO (**d**), NCOA5 (**e**) or PPHLN1 (**f**) (green). STED images were processed using tauSTED Xtend deconvolution. Enlargements of the boxed regions are shown on the right. Scale bars, 1 µm.

### Functional and spatial characterization of the NEAT1-1 proximal proteome

To characterize the NEAT1-1 proximal proteome, we performed Gene Ontology (GO) enrichment analysis using STRING^43^. Enriched cellular component terms included paraspeckles and spliceosomal complexes (**Fig. 6a**), while enriched biological processes included pre-mRNA splicing, 3‘-end processing, RNA surveillance and mRNA maturation (**Fig. 6b**). These annotations connect the identified proteins to nuclear RNA processing and organization.

STRING network analysis^43^, using a high-confidence interaction score threshold of ≥0.7, revealed interconnected groups within the enriched protein set (**Fig. 6c**). Markov clustering (MCL; inflation parameter 4) identified clusters associated with splicing and snRNP complexes, 3‘-end RNA processing, paraspeckle/splicing-associated proteins and other RNA-binding proteins. In addition to these established RNA-associated factors, RhoBAST-ID identified several proteins not previously associated with NEAT1-1, including NCOA5, thereby expanding the repertoire of candidate NEAT1-1-associated proteins.

We next examined the subcellular localization of selected proteomic candidates relative to NEAT1-1 using confocal microscopy and fluorescence lifetime-assisted STED (tauSTED) microscopy followed by tauSTED Xtend deconvolution^44^. Super-resolution imaging of biRhoBAST-tagged NEAT1-1 was enabled by our previously developed RhoBAST-FLIM platform^45^. As a reference protein, we first examined NONO^38, 46^, a well-characterized paraspeckle component (**Fig. 6d**). We subsequently performed initial confocal imaging of five proteins enriched in our dataset: ADAM15, CDH2, NCOA5, PPHLN1 and ILF3, the latter previously identified as a NEAT1-2-proximal protein^47^ (**Supplementary Fig. 12**). Colocalization with NEAT1-1 foci supports association with these assemblies rather than establishing direct RNA binding. Conversely, a lack of detectable colocalization does not exclude interactions outside these foci or transient interactions that may not be captured in static images. Based on the initial observations, NCOA5 and PPHLN1 were selected for further confocal and tauSTED Xtend imaging analysis, which revealed signals near NEAT1-1 foci (**Fig. 6e,f**). Together with their proteomic enrichment, these observations support the spatial association of NCOA5 and PPHLN1 with NEAT1-1-containing assemblies, illustrating how RhoBAST-ID can guide the identification and imaging-based assessment of RNA-proximal proteins.

## Discussion

RhoBAST-ID connects RNA imaging and proximity proteomics through a shared genetically encoded scaffold. Its development from the established biRhoBAST platform^17^ shows that the chemical capabilities of an RNA tag can be extended without altering its sequence or introducing protein effectors. This architecture allows an imaging reporter to be used subsequently for proteomic analysis through a change of ligand, reducing the need to develop separate constructs for these complementary applications. The broader implication is that ligand design can expand the experimental uses of an established RNA scaffold beyond its original optical function.

The probe design brings together two properties that are important for selective labeling: strong RNA binding and low activity before recruitment. Incorporating the weakly binding Thio12 photosensitizer into a heterobivalent ligand enables avidity-driven recognition by biRhoBAST, while intramolecular hetero H-dimer formation suppresses its unbound activity. Extending H-dimer-mediated quenching from fluorescence^33^ to photosensitization therefore provides a means of coupling RNA recognition to chemical activation. This combination is particularly relevant to labeling without removal of unbound probe, as demonstrated in our cellular experiments, where efficient recruitment alone would not prevent reactions arising from photosensitizer remaining in solution.

The current implementation of RhoBAST-ID requires fixation and permeabilization because TMR–Thio12 is not sufficiently cell permeable for live-cell proximity labeling. Nevertheless, fixation largely preserves a snapshot of cellular organization established before labeling, separating the labeling reaction from ongoing cellular responses to reagents and illumination. This may be advantageous when prolonged incubation or illumination would otherwise perturb cellular physiology. The use of fixed cells in O-MAP^27^, HyPro^26^ and the recently reported POCA^28^ approaches further illustrate the value of this format for investigating RNA molecular environments. For RhoBAST-ID, fixation at defined time points could allow comparisons across cellular states, whereas extension to living cells will require probes that retain RNA binding and activation contrast while achieving sufficient cellular entry.

The spatial selectivity of RhoBAST-ID derives from RNA-localized photosensitizer activation and the short lifetime of singlet oxygen, which favors reactions in the vicinity of the target RNA. Related chemistry has been exploited for protein labeling in PDPL^36^ and Lantern^48^ and for RNA labeling in Halo-seq^49^. Singlet oxygen is generally shorter-lived than the phenoxy radicals generated by peroxidases and the activated biotin-AMP intermediates produced by biotin ligases^36^. Nevertheless, intermediate lifetime alone does not determine the effective labeling radius, which also depends on the RNA-tagging and targeting strategy, local quenching, molecular accessibility, probe geometry and labeling conditions^50, 51^. Together with differences in residue reactivity, these factors suggest that RhoBAST-ID and enzyme-based methods may capture overlapping but distinct subsets of RNA-proximal proteins.

Our analysis of NEAT1-1 illustrates the biological information accessible through RhoBAST-ID. Recovery of NONO, SFPQ, PSPC1 and RBM14 connects the measured proximity proteome to established NEAT1-associated protein networks^38, 46, 52^. Enrichment of additional factors involved in splicing and 3ʹ-end processing further characterizes the RNA-processing proteins present in the vicinity of the tagged transcript, without establishing a role for NEAT1-1 in these processes. Although labeling was directed to the NEAT1-1 reporter, the resulting proteome may include proteins shared with NEAT1-2-associated assemblies and therefore does not establish isoform-exclusive associations. NCOA5 and PPHLN1 provide additional candidates supported by both proteomic enrichment and imaging signals near NEAT1-1 foci. These observations support their spatial association with NEAT1-1-containing assemblies, while leaving direct binding and functional roles unresolved. Together, these results provide a focused set of candidates for investigating the molecular environment of NEAT1-1.

More broadly, RhoBAST-ID demonstrates that FLAPs are not limited to molecular imaging but can serve as programmable RNA scaffolds whose function can be extended through engineering of the associated small-molecule ligand. We anticipate that this modular design principle will facilitate the development of additional genetically encoded RNA technologies for light-controlled chemical interrogation of RNA biology, extending the utility of FLAPs beyond imaging toward functional studies of RNA in living systems.

## Methods

### General

Unless otherwise specified, reagents were purchased from commercial suppliers (Thermo Fisher Scientific, Sigma-Aldrich, New England Biolabs, IRIS Biotech, Alfa Aesar and TCI Chemicals) and used without further purification. AttoThio12-NHS was purchased from ATTO-TEC GmbH (Siegen, Germany). The photosensitizer TMR–Thio12 was synthesized in-house as described in the Supplementary Note. After synthesis, the probe was purified by reverse-phase semi-preparative HPLC and its purity was verified by analytical HPLC. Stock solutions were prepared in DMSO, stored at −20 °C, and the final DMSO concentration in all experiments did not exceed 2.5% (v/v).

Absorbance spectra were recorded using a Cary 50 UV–Vis spectrophotometer (Varian). Fluorescence measurements were performed either on a JASCO FP-8500 fluorometer equipped with a temperature controller set to 25 °C or on a Tecan Spark multimode microplate reader at room temperature.

DNA oligonucleotides were purchased from Integrated DNA Technologies (IDT). DNA and RNA concentrations were determined using a NanoDrop One spectrophotometer (Thermo Fisher Scientific). Deionized water was produced using a Milli-Q water purification system (Merck).

DH5α and TOP10 competent cells (Thermo Fisher Scientific) were used for molecular cloning and cultured in Luria–Bertani (LB) medium at 37 °C with shaking at 150 rpm. Restriction digestions were performed using FastDigest restriction enzymes (Thermo Fisher Scientific). Sanger sequencing was performed by Microsynth Seqlab unless stated otherwise.

HEK293T (ACC 635) cells were obtained from DSMZ and maintained at 37 °C in a humidified atmosphere containing 5% CO₂ in Dulbecco’s Modified Eagle Medium (DMEM; 4.5 g/L glucose, 25 mM HEPES, 4 mM L-glutamine, phenol red-free) supplemented with 10% fetal bovine serum, 100 U/mL penicillin and 100 µg/mL streptomycin. Cells were passaged every 2–3 days or upon reaching confluency.

Unless otherwise specified, 6× ASBT buffer consisted of 120 mM Na-HEPES (pH 7.4), 750 mM KCl, 6 mM MgCl_2_ and 0.3% Tween-20. Mg-PBS consisted of Dulbecco’s phosphate-buffered saline (DPBS) supplemented with 1 mM MgCl_2_. 2× Laemmli buffer contained 62.5 mM Tris-HCl (pH 6.8), 2% SDS, 25% glycerol and 5% β-mercaptoethanol (added fresh).

### *In vitro* transcription of biRhoBAST aptamer

A double-stranded DNA template (the sequence is given in the **Supplementary Table 2**) was generated by PCR using Phusion High-Fidelity DNA Polymerase, the mAzurite-biRhoBAST plasmid^17^ as template, the forward primer (5ʹ-TCTAATACGACTCACTATAGGATGTGGGAGGAACCTCCG-3ʹ) and the reverse primer (5ʹ-ATGTGGGTAAGGCCTGCG-3ʹ). In vitro transcription reactions contained 1 μM DNA template, 50 ng/μL T7 RNA polymerase (laboratory-prepared stock), 4 mM each NTP, and transcription buffer (40 mM Tris-HCl, pH 8.1, 2 mM spermidine, 22 mM MgCl_2_, 10 mM DTT and 0.01% Triton X-100). Reactions were incubated at 37 °C for 4 h and treated with DNase I (50 U/mL; Roche) at 37 °C for 30 min.

After addition of one volume of gel loading buffer (100 mM Tris-borate, pH 8.3, 2 mM EDTA in 90% formamide), the aptamer was purified by denaturing polyacrylamide gel electrophoresis. The RNA band was excised and eluted overnight in 0.3 M NaOAc (pH 5.3) at 19 °C. Gel pieces were removed by filtration. RNA was precipitated with isopropanol, washed with 75% ethanol, air-dryed and dissolved in deionized water. RNA concentration was determined using a NanoDrop One spectrophotometer (Thermo Fisher Scientific) based on a molecular weight of 46.6 kDa and an extinction coefficient of 1,412,700 M^−1^ cm^−1^.

### *In vitro* characterization of aptamer:dye complexes

To ensure proper folding, RNA aptamers were diluted in water, heated to 75 °C for 2 min, and cooled to 25 °C over approximately 10 min. 1/5 volume of ASB buffer (6×) was then added and samples were incubated at 25 °C for an additional 10 min. Unless otherwise stated, all measurements were performed in ASB buffer (20 mM HEPES, pH 7.4, 125 mM KCl and 1 mM MgCl_2_).

For fluorescence excitation, emission and absorbance measurements, dyes were diluted to 2 µM in ASB buffer. Measurements were performed in the presence or absence of the indicated RNA aptamer. The aptamer concentration was adjusted to achieve at least 95% dye binding. Aptamer:dye complexes were incubated at room temperature for 1 h before measurements.

Fluorescence turn-on values were determined by measuring the fluorescence of 2 µM dye in the presence and absence of the indicated RNA aptamer. The aptamer concentration was adjusted to ensure at least 95% complexation of the dye. The excitation and emission maxima of each aptamer:dye complex were used as the excitation and detection wavelengths, respectively. Fluorescence turn-on was calculated as the ratio of the fluorescence intensity of the aptamer:dye complex to that of the free dye.

Equilibrium dissociation constants (*K*_D_) of aptamer:dye complexes were determined by fluorescence titrations. Fluorescence was measured as a function of aptamer concentration using a fixed dye concentration. Measurements were performed in ASB supplemented with 0.05% (v/v) Tween 20 at 25 °C. *K*_D_ values were obtained by fitting the fluorescence intensities to Eq. (1) using OriginPro 2015:

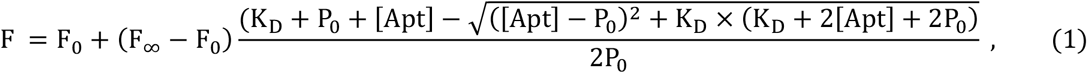

where F is the measured fluorescence intensity, F_0_ is the fluorescence intensity of the free dye, F_∞_ is the fluorescence intensity at saturation, P_0_ is the initial dye concentration, and [Apt] is the aptamer concentration. The fitted fluorescence intensities were converted to the fraction of bound dye (F_b_) according to Eq. (2):

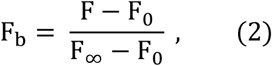

Fluorescence quantum yields (Φ_F_) of free dyes and aptamer:dye complexes were determined by the relative method using tetramethylrhodamine (TMR; Φ_F,ref_ = 0.41 in PBS)^53^ as the reference standard. Absorbance and fluorescence emission spectra (λ_exc_ = 530 nm) were recorded for at least eight dye concentrations with absorbance values ≤ 0.07. For aptamer:dye complexes, the aptamer concentration was held constant at a value sufficient to ensure that ≥95% of the dye is aptamer-bound. The integrated fluorescence emission intensity was plotted against the absorbance at 530 nm, and the slope was determined by linear regression. Fluorescence quantum yields were calculated according to Eq. (3):

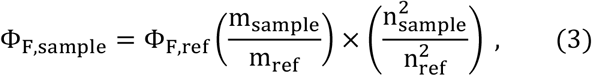

where m is the slope of the integrated fluorescence intensity versus absorbance plot and n is the refractive index of the corresponding solvent.

Singlet oxygen turn-on values were determined using TMR–Thio12 (2 μM) and the singlet oxygen probe ABDA (75 μM) in ASB buffer. Samples were irradiated at either 564 or 582 nm using the excitation light source of a JASCO FP-8500 fluorometer (10 nm bandwidth). Measurements were performed in the presence or absence of biRhoBAST (2 μM, corresponding to >95% dye complexation). The absorbance of ABDA at 381 nm was recorded as a function of irradiation time. The resulting data were fitted by linear regression to obtain the slope (m). Singlet oxygen turn-on was calculated as the ratio of the slope obtained in the presence of biRhoBAST (m_bound_) to that obtained for the free dye (m_free_) at the corresponding irradiation wavelength.

For determination of singlet oxygen quantum yields (Φ_Δ_) of free TMR–Thio12 and aptamer:photosensitizer complexes, reference standards were prepared with absorbance values matched to the corresponding bound complex at the excitation wavelength. Rose Bengal (Φ_Δ_ = 0.75 in PBS)^54^ was used as the reference standard for 564 nm excitation. For measurements at 582 nm, Thio12 was used as the reference because Rose Bengal absorbs only weakly at this wavelength. Photosensitizer concentrations were adjusted to maintain absorbance values below 0.2 at the excitation wavelength. Aptamer concentrations were 20 µM for RhoBAST and 2 µM for biRhoBAST. Samples contained 75 µM ABDA as the singlet oxygen acceptor. The absorbance of ABDA at 381 nm was monitored during irradiation at 564 or 582 nm in 30 s intervals for 3 min using the excitation source of a JASCO FP-8500 fluorometer (10 nm bandwidth). During the initial phase of the reaction, ABDA is present in large excess and its oxidation by singlet oxygen follows pseudo-first-order kinetics. Therefore, the decrease in absorbance at 381 nm was plotted as a function of irradiation time, and the slope of a linear fit was determined. Because this slope reflects the initial oxidation rate of ABDA, the ratio of the slopes (m) was used to calculate the relative singlet oxygen quantum yield. Under identical experimental conditions (solvent, ABDA concentration, irradiation intensity and absorbance at the excitation wavelength), singlet oxygen quantum yields were calculated relative to the reference according to Eq. (4):

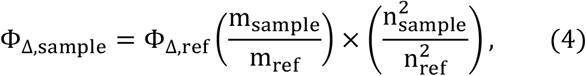

where n is the refractive index of the corresponding solvent. Because the excitation source is not monochromatic and the photosensitizers exhibit different absorption spectra, the number of absorbed photons differs between sample and reference. Therefore, an absorption correction factor (F_C_) was calculated according to Eq. (5):

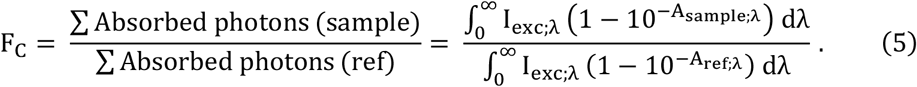

The final singlet oxygen quantum yield was obtained by dividing the value calculated using Eq. (4) by F_C_.

### Expression and purification of MBP

Chemically competent *E. coli* BL21(DE3) cells (Invitrogen) were transformed with the pET-His_6_-MBP-TEV-LIC vector (Addgene plasmid #29708). Single colonies were grown in LB medium supplemented with ampicillin (100 µg/mL) at 37 °C with shaking at 150 rpm. Protein expression was induced at an OD_600_ of 0.6–0.8 by addition of 1 mM isopropyl β-D-1-thiogalactopyranoside (IPTG), followed by shaking for an additional 4–5 h at 37 °C. Cells were harvested by centrifugation (4,000 rpm, 20 min), resuspended in lysis buffer (20 mM HEPES, 300 mM NaCl, 10 mM imidazole, pH 7.4), and lysed by sonication (Sonotrode MS73, 50% power, program 2, 3 × 2 min with 20 s cooling intervals). Cell debris was removed by centrifugation (20,000 rpm, 30 min, 4 °C), and the clarified lysate was filtered through a 0.45 µm syringe filter. The lysate was incubated with 1 mL Ni-NTA agarose slurry for 1 h at 4 °C and loaded onto a gravity-flow column pre-equilibrated with lysis buffer. The resin was washed with 20 mL lysis buffer, and MBP was eluted with 8 mL elution buffer (20 mM HEPES, 300 mM NaCl, 250 mM imidazole, pH 7.4). The eluate was concentrated using Amicon Ultra centrifugal filters (10 kDa MWCO), and the buffer was exchanged to storage buffer (20 mM HEPES, 150 mM NaCl) using a NAP-10 desalting column. To ensure complete removal of residual imidazole, the purified protein was dialyzed using a Slide-A-Lyzer Mini Dialysis Device (20 kDa MWCO) and concentrated again using Amicon Ultra centrifugal filters (10 kDa MWCO). Protein purity was verified by SDS–PAGE. Protein concentration was determined from the absorbance at 280 nm using a NanoDrop One spectrophotometer (Thermo Fisher Scientific) and the Beer–Lambert law with an extinction coefficient of 67,840 M^−1^ cm^−1^.

### *In vitro* biotinylation of MBP using biRhoBAST:TMR–Thio12

Prior to each experiment, biRhoBAST RNA was folded by heating 6 µM RNA in nuclease-free water (22.6 µL) to 75 °C for 2 min, followed by cooling to 25 °C at 0.1 °C s⁻¹. Subsequently, 5 µL of 6× ASBT buffer was added and the sample was incubated at 25 °C for an additional 10 min. For biotinylation reactions, folded biRhoBAST was mixed with MBP (2 µM final concentration) and biotin aniline (2 mM final concentration). TMR–Thio12 (2 µM final concentration) was added immediately before irradiation to obtain a final reaction volume of 30 µL. Control reactions were prepared by individually omitting biRhoBAST, MBP, biotin aniline, TMR–Thio12 or light.

Samples were irradiated for 5 min at room temperature using a 565 nm LED (1.2 mW/cm^2^). The light source was positioned approximately 20 cm from the sample. Dark controls were handled identically but were not irradiated. Following irradiation, samples were first mixed with an equal volume of 2× Laemmli buffer, and later diluted to a final MBP concentration of 0.1 µM in 1× Laemmli buffer and denatured at 95 °C for 10 min. A total of 1.5 pmol MBP (15 µL, 0.1 µM) was loaded per lane. Proteins were separated by SDS–PAGE using homemade 10% polyacrylamide gels and transferred to PVDF membranes. Membranes were blocked with 5% (w/v) BSA for 1 h at room temperature, followed by incubation with streptavidin-HRP (Thermo Fisher Scientific; 1:20,000 in TBST containing 5% (w/v) BSA) for 1 h at room temperature. Membranes were washed three times with TBST and once with TBS before detection using SuperSignal™ West Pico PLUS Chemiluminescent Substrate (Thermo Fisher Scientific). Chemiluminescence was recorded using a ChemiDoc imaging system.

For time-course experiments, samples were irradiated for 0, 2, 5 or 10 min. To investigate the role of singlet oxygen, NaN_3_ was added to a final concentration of 10 mM immediately before irradiation. To prolong the lifetime of singlet oxygen, reactions were performed in 75% D_2_O. To investigate the labeling mechanism, biotin aniline was added either before or immediately after irradiation.

### Plasmid cloning

The GAPDH–biRhoBAST_8_ plasmid was previously generated^17^. To generate a cassette containing six biRhoBAST repeats, six synonymous biRhoBAST sequence variants were designed and assembled into the pAV-U6+27 vector using Golden Gate assembly, yielding pAV-6×biRhoBAST. The final cassette sequence is provided in **Supplementary Table 2** and contains NotI and EcoRV restriction sites upstream of the repeat array and EcoRV and XhoI sites downstream.

The pcDNA5-FRT-NEAT1-1 plasmid was generated by PCR linearization of pcDNA5-FRT using primers that introduced EcoRV and KpnI restriction sites, followed by digestion of the PCR product with EcoRV and KpnI. The NEAT1-1 insert was excised from pCRII_TOPO_hNEAT1 (Addgene plasmid #61518) using the same restriction enzymes, gel-purified and ligated into the digested pcDNA5-FRT backbone.

The pAV-6×biRhoBAST plasmid was digested with EcoRV, and the cassette containing six biRhoBAST repeats was gel-purified. The pcDNA5-FRT-NEAT1-1 plasmid was digested with EcoRV, dephosphorylated and ligated with the purified cassette by blunt-end ligation using T4 DNA ligase. Insertion of one cassette yielded pcDNA5-FRT-biRhoBAST_6_–NEAT1-1, whereas tandem insertion of two cassettes yielded pcDNA5-FRT-biRhoBAST_12_–NEAT1-1.

### Live-cell imaging of stress granules

HEK293T cells were seeded onto poly-D-lysine-coated 8-well µ-slides one day before transfection. Cells were transfected using FuGENE HD with either an untagged GAPDH construct, GAPDH-biRhoBAST_8_, or GAPDH-biRhoBAST_8_ together with GFP-G3BP1 expression plasmids. For co-transfection experiments, GAPDH-biRhoBAST_8_ and GFP-G3BP1 plasmids were used at a DNA ratio of 3:2. Live-cell imaging was performed 36–48 h after transfection.

For imaging, the culture medium was replaced with Leibovitz’s L-15 medium containing Hoechst 33342 (1 µg/mL) and SpyRho (100 nM). To induce stress granule formation, sodium arsenite (NaAsO₂, 500 µM) was added and cells were incubated for 40 min at 37 °C before imaging. Control cells expressing GAPDH-biRhoBAST_8_ alone were imaged both in the presence and absence of sodium arsenite. Images were acquired as described in the Confocal microscopy section.

### Live-cell imaging of NEAT1-1

HEK293T cells were seeded onto poly-D-lysine-coated 8-well µ-slides one day before transfection. Cells were transfected with biRhoBAST_12_-NEAT1-1 or biRhoBAST_6_-NEAT1-1 expression plasmids using FuGENE HD. Live-cell imaging was performed 48 h after transfection. Before imaging, the medium was replaced with Leibovitz’s L-15 medium containing Hoechst 33342 (1 µg/mL) and SpyRho (100 nM). After 1 h, images were acquired as described in the Confocal microscopy section.

### Immunofluorescence

HEK293T cells expressing biRhoBAST_12_–NEAT1-1 or biRhoBAST_6_–NEAT1-1 were washed once with Mg-PBS and fixed with 2% formaldehyde in Mg-PBS for 15 min at room temperature. Residual formaldehyde was quenched by two successive incubations with 250 mM glycine in Mg-PBS for 5 min each. Cells were washed three times with Mg-PBS (2 min between washes) and permeabilized with 0.1% Triton X-100 in Mg-PBS for 15 min at room temperature, followed by three additional washes with Mg-PBS.

Cells were then blocked with 5% (w/v) BSA in Mg-PBS for 1 h at room temperature. Primary antibodies diluted in blocking buffer were incubated with the cells for 1 h at room temperature. Cells were washed three times with blocking buffer (5 min per wash) and subsequently incubated with the appropriate Alexa Fluor 488-conjugated secondary antibodies in blocking buffer for 1 h at room temperature. After three washes with blocking buffer and one wash with Mg-PBS, cells were incubated with Hoechst 33342 (1 µg/mL) and SpyRho (50 nM) in Mg-PBS immediately before imaging. Images were acquired as described in the Confocal microscopy section.

Primary and secondary antibodies used in this study are listed in **Supplementary Table 3**.

### Photo-induced proximity labeling in mammalian cells

HEK293T cells were seeded at the desired density onto poly-D-lysine-coated 8-well µ-slides one day before transfection. Cells were transfected using FuGENE HD with GAPDH-biRhoBAST_8_, or, for control experiments, an untagged GAPDH expression plasmid. After 36–48 h, stress granule formation was induced by incubation with 500 µM sodium arsenite in complete DMEM for 40 min. For NEAT1-1 labeling experiments, HEK293T cells were transfected with biRhoBAST_12_–NEAT1-1 or biRhoBAST_6_–NEAT1-1 and processed identically, except that sodium arsenite treatment was omitted.

Cells were washed once with Mg-PBS and fixed with 2% formaldehyde in Mg-PBS for 15 min at room temperature. Residual formaldehyde was quenched by two consecutive incubations with 250 mM glycine in Mg-PBS for 5 min each. Cells were washed three times with Mg-PBS (2 min per wash), permeabilized with 0.1% Triton X-100 in Mg-PBS for 15 min at room temperature, and washed three additional times with Mg-PBS (2 min per wash). Cells were incubated with 50 nM TMR–Thio12 (prepared from a 5 µM stock solution in DMSO) and 1 mM biotin-aniline for 30 min at room temperature in the dark. Samples were then irradiated for 10 min at room temperature using a 565-nm LED (Thorlabs M565L3) positioned 20 cm from the samples, with an irradiance of 1.2 mW/cm^2^ at the sample plane. After irradiation, cells were washed three times with Mg-PBS (2 min per wash) to remove excess biotin aniline and blocked overnight at 4 °C with 300 µL Mg-PBS containing 2% (w/v) BSA.

The following day, cells were incubated with Alexa Fluor 647-conjugated streptavidin (1 µg/mL) diluted in Mg-PBS containing 0.1% (w/v) BSA for 2 h at room temperature. Cells were washed three times with Mg-PBS (2 min per wash) and incubated with Hoechst 33342 (1 µg/mL) and SpyRho (50 nM) in Mg-PBS immediately before imaging. Images were acquired as described in the Confocal microscopy section.

### Confocal microscopy

Confocal imaging was performed on a point-scanning Nikon A1R confocal microscope equipped with a hybrid scanner (galvano/resonant), four GaAsP detectors, and a temperature-controlled live-cell imaging chamber. Images were acquired using a Nikon N Apo 60× oil immersion objective (NA 1.4 λs, WD 0.14 mm). Hoechst 33342 was excited at 405 nm and detected using a 450 ± 25 nm emission filter. GFP was excited at 488 nm and detected using a 525 ± 25 nm emission filter. SpyRho and TMR–Thio12 were excited at 561 nm and detected using a 595 ± 25 nm emission filter. Alexa Fluor 647 was excited at 640 nm and detected using a 700 ± 37.5 nm emission filter. Laser powers and detector settings were optimized for each experiment and kept constant within the same experiment. Z-stack images were acquired with a step size of 250–500 nm. Images were acquired using NIS-Elements software (version 5.11.01), processed with Fiji/ImageJ, and background corrected by subtracting the mean fluorescence intensity of a cell-free region from the entire image.

### Streptavidin blotting

GAPDH- or NEAT1-1-labeled HEK293T cells (approximately 2.5 × 10^6^ cells) were harvested by scraping into DPBS supplemented with 0.1% (v/v) Tween 20 (PBST). Cells were pelleted by centrifugation (2,000 rpm, 10 min, 4 °C), the supernatant was removed, and the pellets were flash-frozen in liquid nitrogen and stored at −80 °C until use. Cell pellets were lysed in 300 µL lysis buffer (RIPA buffer supplemented with 250 mM Tris-HCl, 2% (w/v) SDS, 50 mM DTT, 1 mM PMSF and EDTA-free protease inhibitor) on ice for 20 min. Lysates were sonicated using a Bioruptor Pico (15 cycles, 30 s on/30 s off, 4 °C) until fully clarified. MgCl_2_ was then added to a final concentration of 2 mM, followed by incubation with Turbo DNase (2 µL, 4 U) and Benzonase (1 µL, 250 U) for 1 h at 37 °C with shaking (900 rpm). Samples were subsequently decrosslinked at 95 °C for 2 h with shaking (900 rpm) and clarified by centrifugation (15,000 rpm, 30 min, room temperature).

Protein concentrations were determined using the Pierce™ 660 nm Protein Assay and normalized prior to analysis. Equal amounts of protein (20 µg) were separated on 4–20% Mini-PROTEAN® TGX™ precast gels (Bio-Rad), transferred to PVDF membranes, and stained with Ponceau S to verify equal loading. Membranes were blocked with 5% (w/v) BSA for 1 h at room temperature, washed three times with TBST (5 min per wash), and incubated with streptavidin-HRP (1:20,000 in TBST containing 5% (w/v) BSA) for 1 h at room temperature. Membranes were washed three times with TBST and once with TBS before chemiluminescent detection using SuperSignal™ West Pico PLUS substrate (Thermo Fisher Scientific, #34580). Images were acquired using a ChemiDoc imaging system.

### NEAT1-1 labeling: Sample preparation

For proteomic analysis, HEK293T cells expressing biRhoBAST_6_–NEAT1-1, biRhoBAST_12_–NEAT1-1 or untagged NEAT1-1 were fixed, permeabilized and incubated with TMR–Thio12 and biotin-aniline as described above. Cells were irradiated while attached to 60 mm culture dishes for 10 min at room temperature using a 590-nm LED spotlight (Advanced Illumination SL246N-59024H) equipped with a homogenizer, positioned 10 cm from the samples, with a measured irradiance of 21 mW/cm^2^ at the sample plane. Cells (approximately 5 × 10^6^ obtained from two 60-mm dishes; three replicates per experimental condition) were harvested by scraping into 1x PBST (Dulbecco’s phosphate-buffered saline (DPBS) supplemented with 0.1% Tween 20). After pelleting by centrifugation at 2000 r.p.m. for 10 min at 4 °C, the remaining buffer was aspirated, and the pellets were flash frozen in liquid nitrogen and stored at −80 °C until use. Cell pellets were lysed in 500 µL lysis buffer (RIPA buffer supplemented with 250 mM Tris-HCl, 2% SDS, 50 mM DTT, 1mM PMSF and 1x EDTA-free protease inhibitor) about 20 mins (in ice). Samples were then sonicated using Bioruptor Pico at 4 °C for 25 cycles (one cycle : 30s on, 30s off) until it turns clear. Lysates (with 2mM Mg) were incubated with 2 µL DNase (Turbo DNase, 4 U) and 1 µL benzonase (250 U) at 37 °C for 1h with vigorous shaking at 900 r.p.m. Decrosslinking was done at 95 °C for 2h at 900 r.p.m. Further, the lysates were clarified at 15000 r.p.m at room temperature for 30 mins and soluble protein was quantified by Pierce 660 nm assay (Thermo Scientific, 22660). For each sample, an aliquot containing 900 µg of protein was mixed with an equal volume of dilution buffer (RIPA buffer supplemented with 1× protease inhibitors) to reduce the SDS concentration to 1%. For streptavidin enrichment, to each sample 100 µL Pierce™ Streptavidin Magnetic Beads (Thermo Fisher Scientific, 88816) that had been equilibrated with diluted lysis buffer (1% SDS, 175 mM Tris-HCl containing RIPA buffer) was added. Samples were rocked end over end for 4h at room temperature. Streptavidin beads were then washed with diluted lysis buffer (3 times), once with 1M KCl, 0.1 M Na_2_CO_3_, 2M Urea (in 10 mM Tris-HCl, pH 8) and twice with diluted lysis buffer. Further the beads were resuspended in 2×30 µL, 1x Laemmli buffer (supplemented with 10 mM Biotin) and eluted with boiling at 95 °C for 10 mins.

The eluted protein samples were subjected to the SP3 protocol^55^ conducted on the KingFisher Apex™ platform (Thermo Fisher). For digestion, trypsin was used in a 1:20 ratio (protease:protein) in 50 mM N-2-hydroxyethylpiperazine-N-2-ethanesulfonic acid (HEPES) supplemented with 5 mM Tris(2-carboxyethyl)phosphine hydrochloride (TCEP) and 20 mM 2-chloroacetamide (CAA). Digestion was carried out for 5 hours at 37 °C.

### NEAT1-1 labeling: LC-MS/MS data acquisition and analysis

For TMT-based quantitative proteomics, up to 10 µg of peptide material per sample was labeled using TMT10plex™ reagents as previously described^56^. Following labeling, samples were combined for multiplexed analysis, desalted using an Oasis® HLB µElution Plate (Waters) according to the manufacturer’s instructions, pooled, and dried by vacuum centrifugation.

Peptides were separated by nanoLC using an UltiMate 3000 RSLCnano system (Thermo Fisher Scientific) equipped with C18 trapping and analytical columns (µ-Precolumn C18 PepMap 100, Thermo Fisher Scientific; nanoEase M/Z HSS T3, Waters). Samples were loaded onto the trapping column at 30 µL min⁻¹ for 6 min in 0.05% trifluoroacetic acid (TFA). Chromatographic separation was performed at 0.3 µL min⁻¹ using a 90-min gradient of solvent B (3% DMSO, 0.1% formic acid in acetonitrile) in solvent A (3% DMSO, 0.1% formic acid in water). The gradient consisted of 2–8% B over 6 min, 8–28% B over 66 min, 28–40% B over 10 min, and 40–80% B over 0.5 min, followed by an 80% B wash for 2 min and re-equilibration to 2% B for 5.5 min.

Eluting peptides were introduced into a Q Exactive™ Plus mass spectrometer (Thermo Fisher Scientific) through a Pico-Tip emitter (360 µm outer diameter × 20 µm inner diameter, 10 µm tip; CoAnn Technologies) using a spray voltage of 2.2 kV. The capillary temperature was maintained at 275°C. Full MS spectra were acquired in profile mode over an m/z range of 375–1,200 at a resolution of 70,000 at m/z 200 in the Orbitrap. The maximum injection time was 250 ms, with an automatic gain control (AGC) target of 3 × 10⁶. Data-dependent acquisition (DDA) was used for MS/MS acquisition. MS/MS spectra were acquired in the Orbitrap at a resolution of 35,000, with a maximum injection time of 120 ms and an AGC target of 2 × 10⁵. Peptide fragmentation was performed using higher-energy collisional dissociation (HCD) with a normalized collision energy of 32%. MS/MS spectra were acquired in profile mode using a quadrupole isolation window of 0.7 m/z. Dynamic exclusion was enabled for 30 s. The peptide match algorithm was set to “preferred”, charge-state exclusion was set to “unassigned”, and precursor ions with charge states 2–4 were selected for fragmentation.

### Proteomic data processing and analysis

Raw mass spectrometry files were converted to mzML format using MSConvert (ProteoWizard), with peak picking, 64-bit encoding, zlib compression, and filtering to retain the 1,000 most intense peaks. The resulting files were searched using MSFragger within FragPipe v23.0^57^ against the *Homo sapiens* UniProt FASTA database (UP000005640; ID9606; 20,594 entries; database generated 26 October 2022 and downloaded 11 January 2023), supplemented with common contaminants and reversed protein sequences. Carbamidomethylation of cysteine residues (+57.0215 Da) and TMT modification of lysine residues (+229.1629 Da) were specified as fixed modifications. Oxidation of methionine (+15.9949 Da), protein N-terminal acetylation (+42.0106 Da), and TMT modification of peptide N-termini (+229.1629 Da) were specified as variable modifications. Mass tolerances of 20 ppm were used for both MS1 and MS2 spectra. Proteins were digested in silico using trypsin, allowing a maximum of two missed cleavages and requiring a minimum peptide length of seven amino acids. Peptide- and protein-level false discovery rates (FDRs) were controlled at 1%. The default FragPipe workflow settings were otherwise used.

Protein-level output from FragPipe was subsequently processed in R. Contaminant and reverse-sequence proteins were removed, and proteins quantified using at least two razor peptides were retained, resulting in a total of 4,915 proteins. TMT reporter-ion intensities were log2-transformed and normalized using variance-stabilizing normalization (VSN) implemented in the limma package. For visualization, protein abundances were normalized to the median abundance of the control replicates. Differential protein abundance was assessed using the moderated *t*-test implemented in limma, with biological replicate information included as a factor in the design matrix. For comparisons of each biRhoBAST-tagged reporter with the untagged control, FDR values were taken from the limma analysis. Proteins with a limma-adjusted FDR ≤ 0.05 and a fold change ≥ 1.5 were classified as enriched hits.

### STRING network and functional enrichment analysis

Protein–protein association and functional enrichment analyses were performed using STRING (v12.5). The 39 proteins meeting the enrichment criteria (limma-adjusted FDR ≤ 0.05; fold change ≥ 1.5) in at least one of the 6× or 12× biRhoBAST comparisons with the untagged control were submitted to STRING using *Homo sapiens* as the reference organism. For network visualization, the physical subnetwork was used, considering interactions supported by experimental evidence and curated databases. Text-mining and evidence-transfer channels were excluded. A minimum interaction score of 0.7 (high confidence) was applied, and no additional first- or second-shell interactors were added. Edge thickness represents the STRING interaction confidence.

Network modules were identified using the MCL implemented in STRING with an inflation parameter of 4. Interactions between different MCL clusters were displayed as faded edges. Proteins without qualifying STRING interactions were retained and displayed separately rather than excluded from the analysis.

Gene Ontology (GO) enrichment analysis was performed in STRING using the experimentally detected proteome (4,915 proteins) as the statistical background rather than the whole-genome background. Then, GO Cellular Component and Biological Process terms were analyzed. Enrichment strength was defined by STRING as the log10 ratio of the observed number of proteins annotated with a term to the number expected in the statistical background. In enrichment plots, circle size represents the number of proteins associated with each term and color represents the false discovery rate (FDR).

### tauSTED imaging

tauSTED imaging was performed using a Leica STELLARIS 8 STED microscope equipped with FALCON fluorescence lifetime imaging capability, an 80-MHz white-light laser (WLL, 440–790 nm), three STED depletion lasers (589, 660 and 775 nm), spectrally tunable HyD photon-counting detectors and an HC PL APO 86×/1.20 W motCORR STED WHITE water-immersion objective at the EMBL Imaging Centre (Heidelberg, Germany). biRhoBAST-binding dyes were excited at 560 nm and depleted with a 660-nm STED laser, with fluorescence emission detected at 567–646 nm. Alexa Fluor 488 used for immunofluorescence imaging was excited at 491 nm and depleted with a 589-nm STED laser, with fluorescence emission detected at 500–550 nm. Unless otherwise stated, STED images were acquired using 5% depletion-laser power. For imaging experiments combining biRhoBAST:SpyRho with Alexa Fluor 488–based immunofluorescence staining of NONO, STED images were acquired using 30% depletion-laser power for both channels.

tauSTED image reconstruction was performed using the tauSTED analysis module in Leica Application Suite X (LAS X) FLIM/FCS software (version 4.9.0). The τ-background suppression, τ-strength, and time-gate parameters were manually optimized to maximize the super-resolved signal while minimizing background and noise. τ-background suppression was enabled for all analyses. For gated STED imaging, the detection gate was set to 0–6 ns for Alexa Fluor 488 and to 2–6 ns for the biRhoBAST-binding dyes. tauSTED Xtend deconvolution was subsequently performed using the built-in tauSTED Xtend module, with the deconvolution strength, smooth, and low-intensity parameters set to 5, 0, and 100, respectively. The same tauSTED Xtend settings were applied to all images within each matched comparison group. Processed images were exported and further analyzed in Fiji. For imaging experiments combining biRhoBAST:SpyRho with Alexa Fluor 488–based immunofluorescence staining of NONO, XY drift during image acquisition was corrected using the Fiji plugin Fast4DReg based on cross-correlation analysis.^58, 59^ Detailed tauSTED reconstruction and tauSTED Xtend deconvolution parameters are provided in **Supplementary Table 4**.

### Use of generative AI

OpenAI ChatGPT was used to assist with language editing, consistency, and to improve the clarity of the text. All AI-assisted content was critically reviewed and edited by the authors, who take full responsibility for the final content of the manuscript.

## Data availability

The data that support the findings of this study are available within the paper and its Supplementary Information. The full image dataset is available from the corresponding author upon request. The mass spectrometry proteomics data have been deposited to the ProteomeXchange Consortium via the PRIDE^60^ partner repository with the dataset identifier <u>PXD086519</u>.

## Acknowledgements

We thank all members of the Sunbul group for helpful discussions and valuable feedback. M.S. was supported by the Deutsche Forschungsgemeinschaft (DFG, German Research Foundation) – project number 503107812 (SU 1445/1-1) and European Research Council (ERC) – project number 101125209 (RNAPhotoCat – ERC CoG). We thank the Nikon Imaging Center Heidelberg for access to its imaging facilities. We acknowledge the access and services provided by the Imaging Centre at the European Molecular Biology Laboratory (EMBL IC), generously supported by the Boehringer Ingelheim Foundation. We thank Leica Microsystems for their support and the EMBL Proteomics Core Facility (Heidelberg, Germany) for performing the TMT-based proteomics measurements and data analysis. X.-X.C. thanks the Alexander von Humboldt Foundation for a postdoctoral fellowship. We also thank Danylo Rokytskyy and Chengshi Xu for their contribution to the generation of plasmids containing synonymous repeats of biRhoBAST.

## Contributions

M.S. conceived the study and supervised the research. D.S. performed mammalian cell experiments, confocal microscopy, in vitro biotinylation experiments, proteomic sample preparation, and data analysis. N.K. synthesized the probes and performed their photophysical characterization. D.S. and J.A.C.S. performed the molecular cloning. X.X.C. performed STED microscopy and analyzed the corresponding data. M.S. wrote the manuscript with contributions from all co-authors. All authors reviewed and approved the final manuscript.

