## Supplementary Information for "RhoBAST-ID enables proximity labeling using a genetically encoded light-up aptamer"

* Corresponding author: msunbul@uni-heidelberg.de

### Supplementary Figures

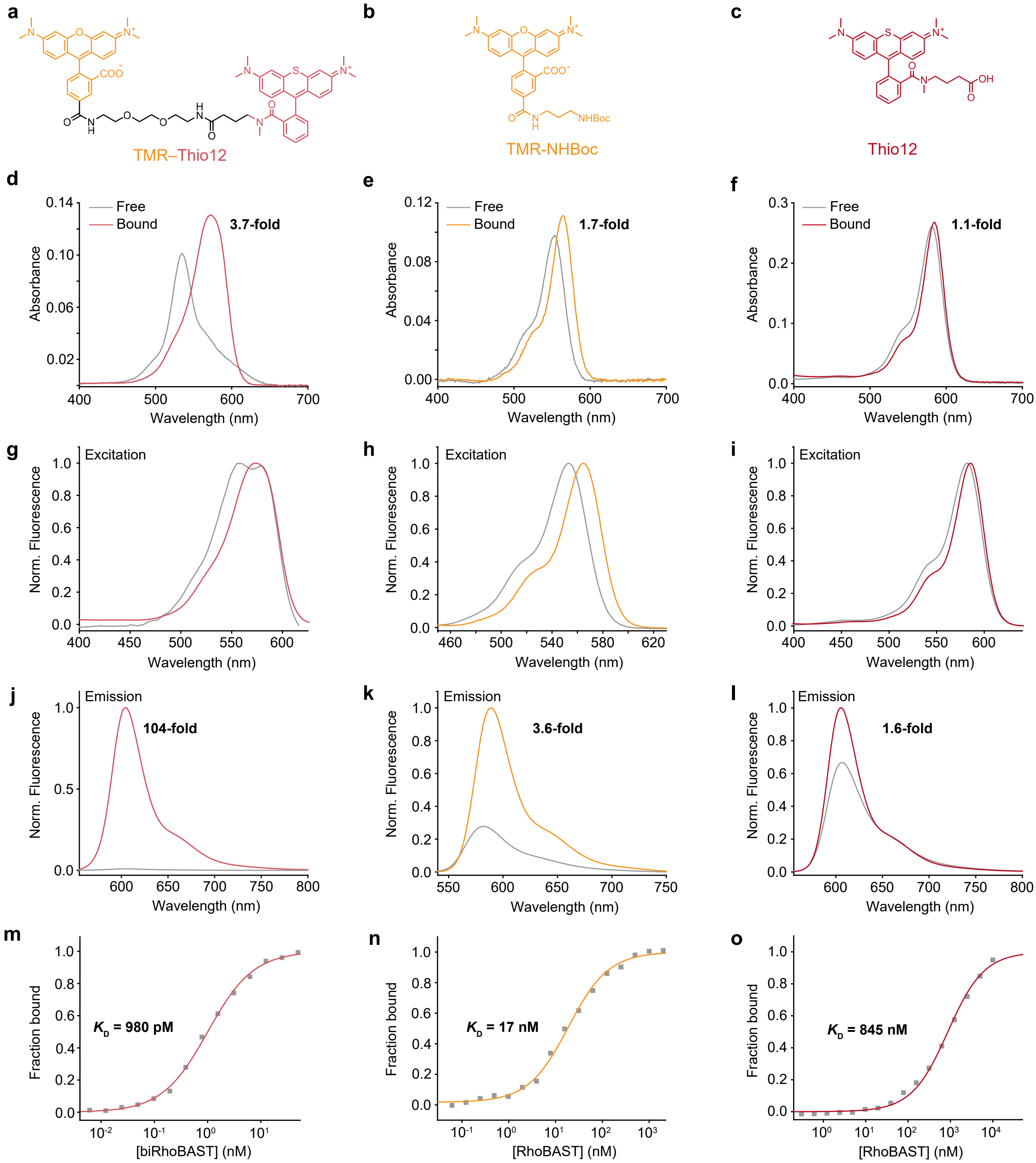


**Supplementary Figure 1 | Photophysical and binding properties of TMR–Thio12, TMR–NHBoc and Thio12.** **a–c,** Chemical structures of TMR–Thio12 (**a**), TMR–NHBoc (**b**) and Thio12 (**c**). **d–f,** Absorption spectra of TMR–Thio12 (**d**), TMR–NHBoc (**e**) and Thio12 (**f**) in the absence (grey) and presence (colored) of their cognate aptamers. **g–i,** Corresponding normalized fluorescence excitation spectra. **j–l,** Corresponding normalized fluorescence emission spectra. The indicated absorbance fold change represents the ratio of the absorbance of the aptamer-bound probe to that of the free probe, measured at the absorption maximum of the bound form. The indicated fluorescence fold change represents the ratio of the fluorescence intensity of the aptamer-bound probe to that of the free probe, measured at the emission maximum of the bound form upon excitation at its excitation maximum. Absorption and fluorescence measurements were performed in ASB at 25 °C using 2 µM probe and 2 µM biRhoBAST for TMR–Thio12, 4 µM RhoBAST for TMR–NHBoc and 20 µM RhoBAST for Thio12. **m–o,** Binding isotherms of TMR–Thio12 with biRhoBAST (**m**), TMR–NHBoc with RhoBAST (**n**) and Thio12 with RhoBAST (**o**). Measurements were performed in ASB supplemented with 0.05% Tween-20 at 25 °C using 80 pM TMR–Thio12 (**m**), 1 nM TMR–NHBoc (**n**) and 50 nM Thio12 (**o**).

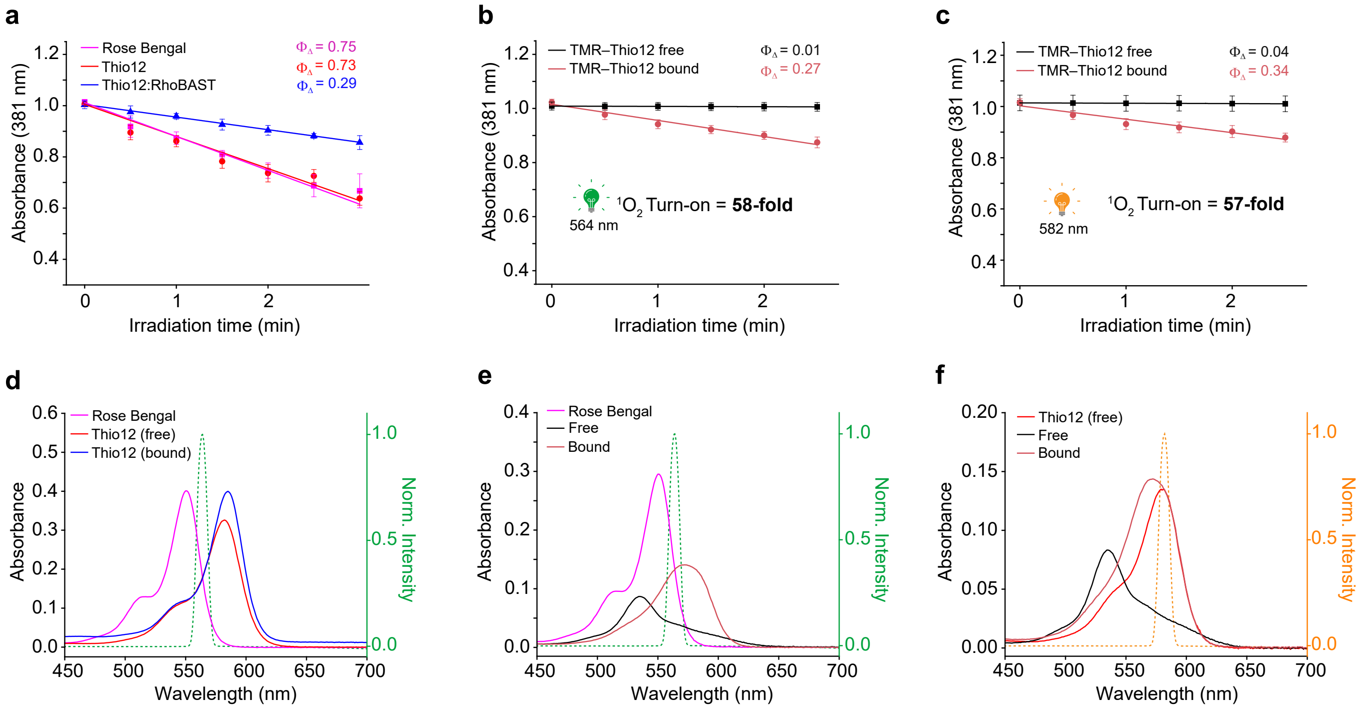


**Supplementary Figure 2 | Determination of singlet oxygen quantum yields and turn-on. a,** Time-dependent decrease in ABDA (75 µM) absorbance during irradiation at 564 nm for Rose Bengal (RB; magenta, 4.7 µM), free Thio12 (red, 2 µM) and RhoBAST-bound Thio12 (blue; 2.7 µM Thio12 and 20 µM RhoBAST) in ASB. Rose Bengal was used as the reference for determination of singlet oxygen quantum yields[1]. **b,** Time-dependent decrease in ABDA (75 µM) absorbance during irradiation at 564 nm for free TMR–Thio12 (black, 2 µM) and biRhoBAST-bound TMR–Thio12 (brick red; 2 µM TMR–Thio12 and 2 µM biRhoBAST) in ASB. RB (4.1 µM) was used as the reference for determination of singlet oxygen quantum yields. **c,** Time-dependent decrease in ABDA (75 µM) absorbance during irradiation at 582 nm for free TMR–Thio12 (black, 2 µM) and biRhoBAST-bound TMR–Thio12 (brick red; 2 µM TMR–Thio12 and 2 µM biRhoBAST) in ASB. Thio12 (1.3 µM) was used as the reference for determination of singlet oxygen quantum yields. Photosensitizer concentrations were adjusted to obtain comparable absorbance at the corresponding irradiation wavelength. Differences in the number of photons absorbed by the sample and reference were accounted for using the absorption correction described in the Methods. **d–f,** Emission spectra of the irradiation light sources centered at 564 nm (green) or 582 nm (amber), overlaid with the absorption spectra of the corresponding photosensitizers analyzed in **a–c**, respectively. Singlet oxygen turn-on was calculated as the ratio of the slopes of the linear fits to the ABDA absorbance decrease for the aptamer-bound and free photosensitizer at the corresponding irradiation wavelength.

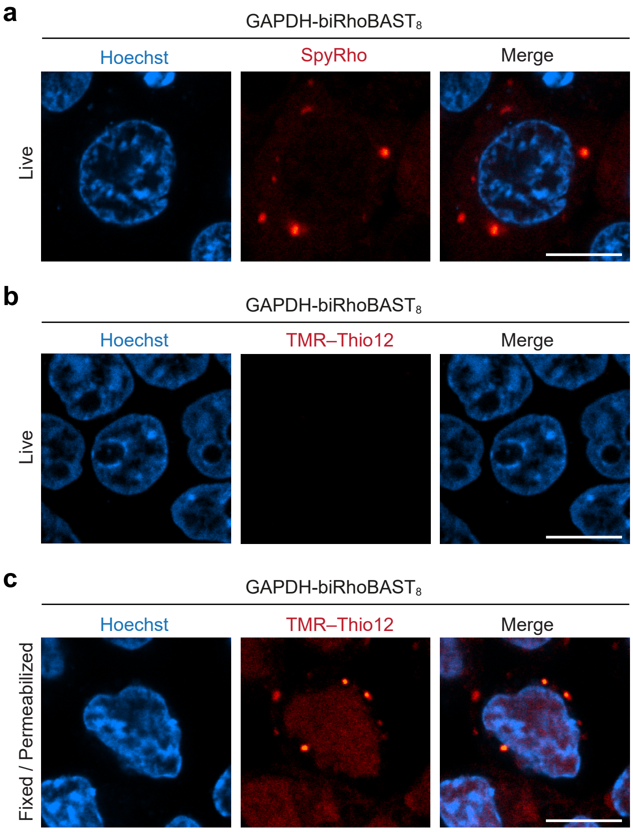


**Supplementary Figure 3 | Cellular permeability of TMR–Thio12. a,b,** Live-cell confocal imaging of HEK293T cells expressing GAPDH–biRhoBAST$_8$ following sodium arsenite treatment in the presence of 100 nM SpyRho (**a**) or 100 nM TMR–Thio12 (**b**). **c,** Confocal imaging of fixed and permeabilized HEK293T cells expressing GAPDH–biRhoBAST$_8$ in the presence of 100 nM TMR–Thio12. Images are representative of at least three independent experiments. Scale bars, 10 μm.

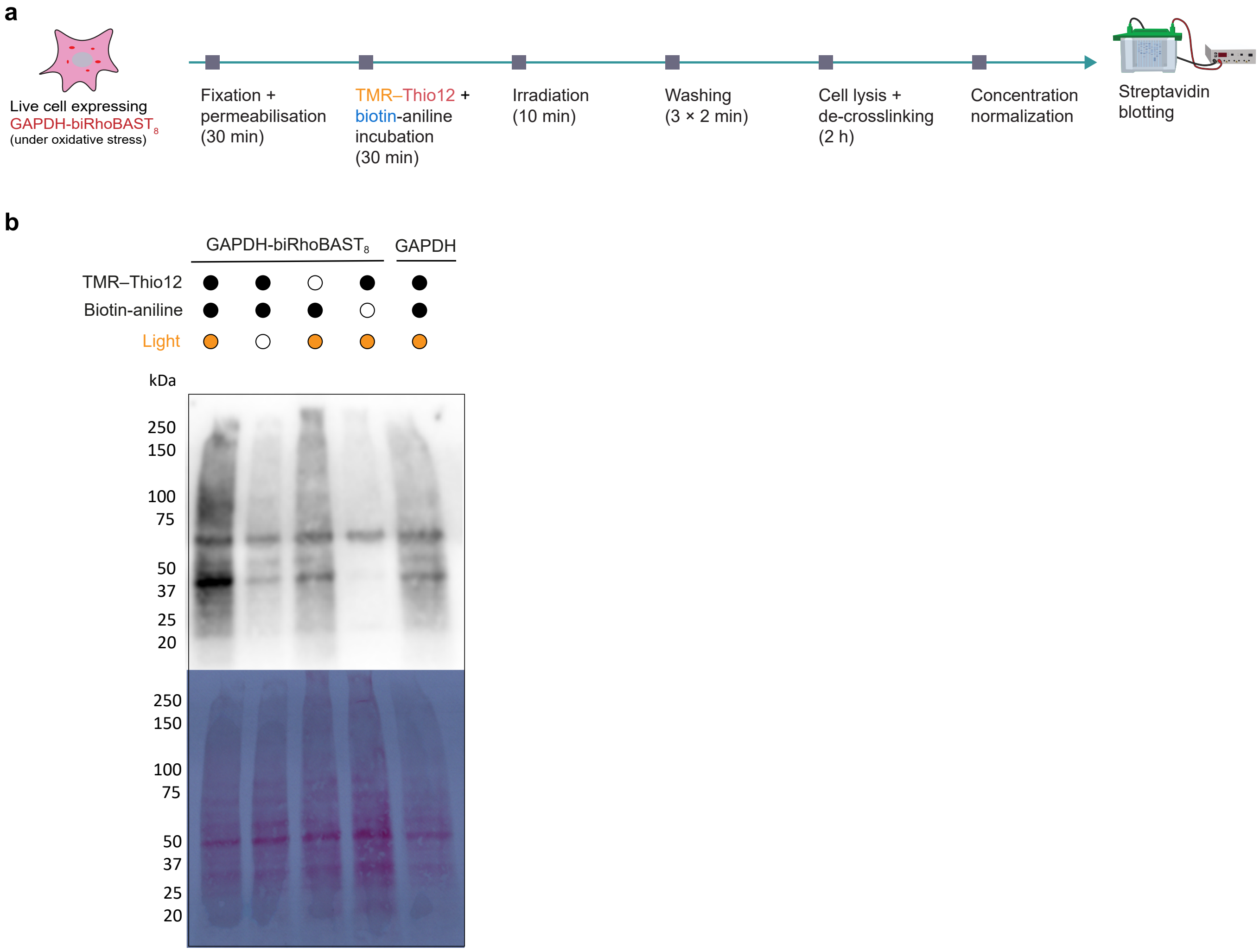


**Supplementary Figure 4 | Streptavidin blot analysis of RhoBAST-ID proximity labeling in mammalian cells expressing GAPDH–biRhoBAST$_8$ under oxidative stress. a,** Schematic representation of the workflow for RhoBAST-ID proximity labeling followed by cell lysis, de-crosslinking and streptavidin blot analysis. **b,** Streptavidin blot analysis of RhoBAST-ID labeling in cells expressing GAPDH–biRhoBAST$_8$ or untagged GAPDH under the indicated conditions. Ponceau S staining is shown as a loading control.

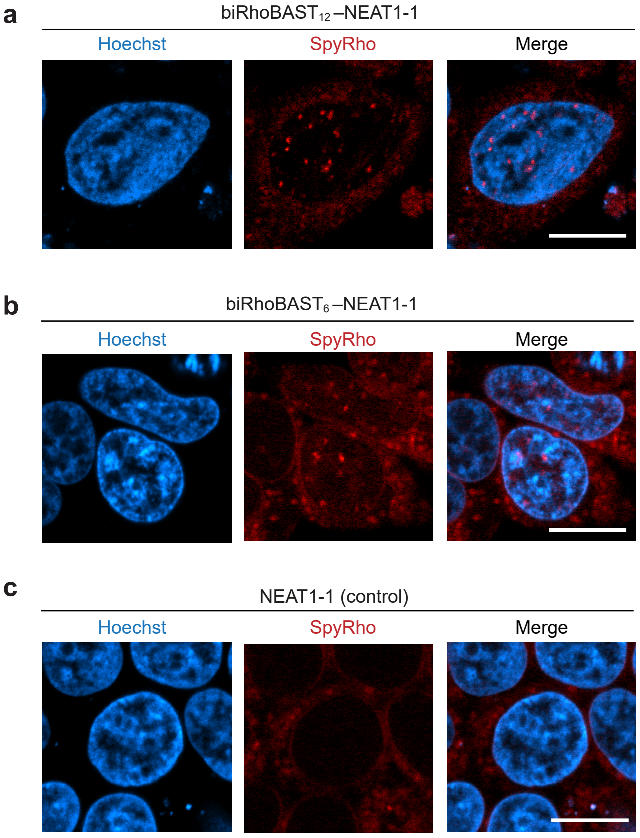


**Supplementary Figure 5 | Live-cell imaging of biRhoBAST-tagged NEAT1-1. a–c,** Live-cell confocal images of HEK293T cells expressing NEAT1-1 tagged with twelve biRhoBAST copies (**a**), NEAT1-1 tagged with six copies (**b**), or untagged NEAT1-1 (**c**). Cells were incubated with 100 nM SpyRho, and nuclei were stained with Hoechst 33342 (1 µg/ml). Images are representative of at least three independent experiments. Scale bars, 10 µm.

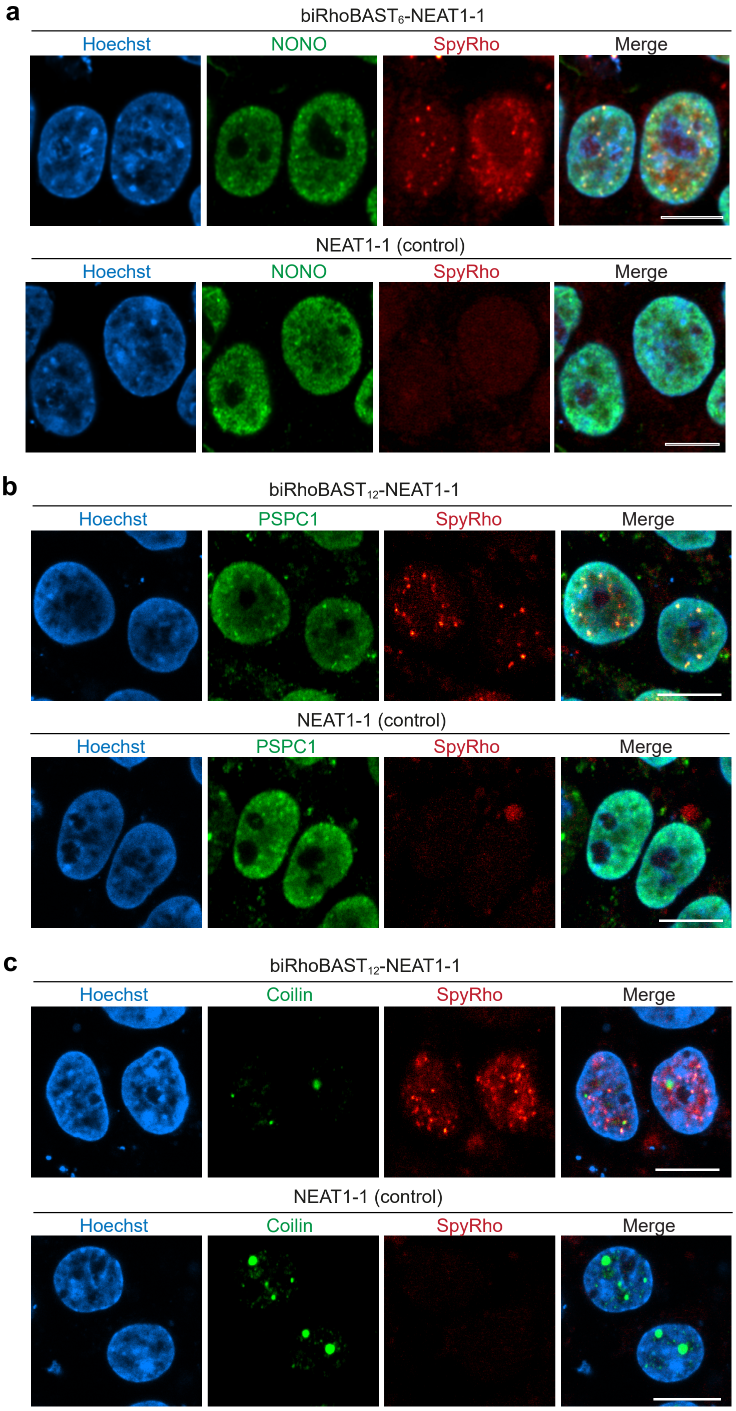


**Supplementary Figure 6 | Validation of biRhoBAST$_6$ and biRhoBAST$_{12}$ tagged NEAT1-1 localization using nuclear body markers. a, b, c,** Confocal imaging of HEK293T cells expressing biRhoBAST$_6$–NEAT1-1, biRhoBAST$_{12}$–NEAT1-1 or untagged NEAT1-1 following immunofluorescence staining for NONO (**a**), PSPC1 (**b**) or coilin (**c**). NONO and PSPC1 are established paraspeckle proteins and NEAT1 interactors, whereas coilin is a Cajal body marker and was used as a negative control for colocalization with NEAT1-1. biRhoBAST$_6$–NEAT1-1 and biRhoBAST$_{12}$–NEAT1-1 were visualized with 50 nM SpyRho, and nuclei were stained with Hoechst 33342. NONO, PSPC1 and coilin were detected using the corresponding primary antibodies and Alexa Fluor 488-conjugated secondary antibodies. Images are representative of at least three independent experiments. Scale bars, 10 μm.

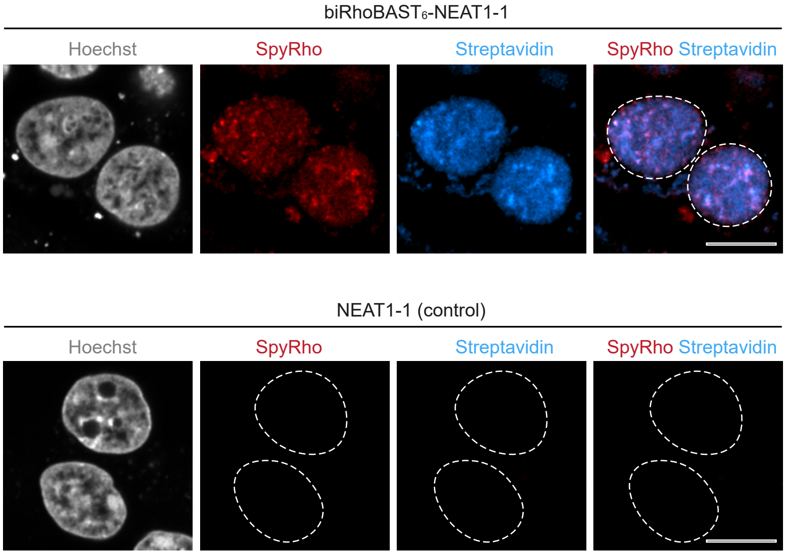


**Supplementary Figure 7 | Fluorescence microscopy validation of RhoBAST-ID proximity labeling in mammalian cells expressing biRhoBAST$_6$–NEAT1-1.** Confocal imaging of RhoBAST-ID proximity labeling in cells expressing biRhoBAST$_6$–NEAT1-1 or untagged NEAT1-1. Biotinylated proteins were visualized with fluorescent streptavidin and biRhoBAST$_6$–NEAT1-1 with SpyRho. Scale bars, 10 μm.

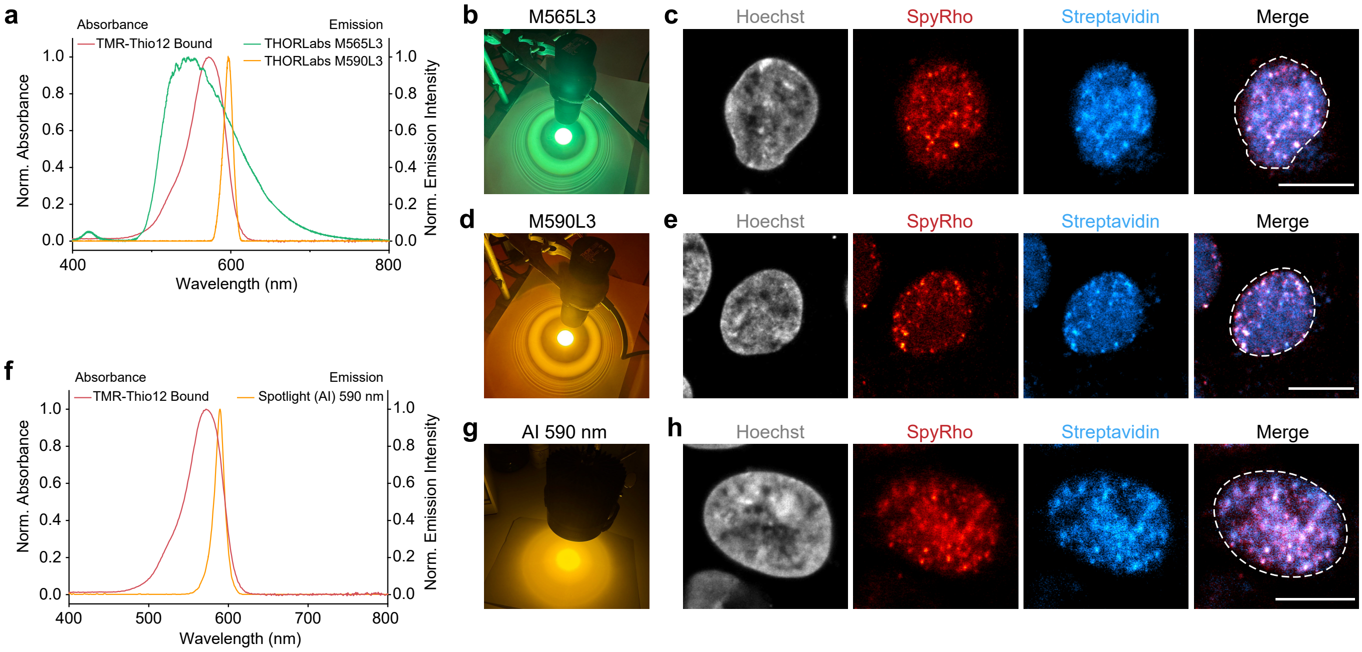


**Supplementary Figure 8 | Comparison of illumination setups for RhoBAST-ID proximity labeling. a,** Normalized absorption spectrum of biRhoBAST-bound TMR–Thio12 (2 µM TMR–Thio12 and 2 µM biRhoBAST; red) and normalized emission spectra of the THORLabs M565L3 (green) and M590L3 (amber) LEDs. **b,** THORLabs M565L3 LED equipped with a focusing lens. **c,** Confocal imaging of RhoBAST-ID proximity labeling in cells expressing $biRhoBAST_{12}$–NEAT1-1. Samples were irradiated for 10 min at room temperature using a 565-nm LED (THORLabs M565L3), positioned 20 cm from the samples, with an irradiance of 1.2 $mW/cm^2$ at the sample plane. **d,** THORLabs M590L3 LED equipped with a focusing lens. **e,** Confocal imaging of RhoBAST-ID proximity labeling in cells expressing $biRhoBAST_{12}$–NEAT1-1. Samples were irradiated for 10 min at room temperature using a 590-nm LED (THORLabs M590L3), positioned 20 cm from the samples, with an irradiance of 0.5 $mW/cm^2$ at the sample plane. **f,** Normalized absorption spectrum of biRhoBAST-bound TMR–Thio12 (2 µM TMR–Thio12 and 2 µM biRhoBAST; brick red) and normalized emission spectrum of the Advanced Illumination Spotlight SL246N-59024H (amber). **g,** Advanced Illumination Spotlight SL246N-59024H equipped with a homogenizer. **h,** Confocal imaging of RhoBAST-ID proximity labeling in cells expressing $biRhoBAST_{12}$–NEAT1-1. Samples were irradiated for 10 min at room temperature using a 590-nm LED (Advanced Illumination Spotlight SL246N-59024H), positioned 30 cm from the samples, with a measured irradiance of 5.1 $mW/cm^2$ at the sample plane. For **c,e,h**, cells expressing $biRhoBAST_{12}$–NEAT1-1 were incubated with 50 nM TMR–Thio12 and 1 mM biotin-aniline before irradiation; biotinylated proteins were visualized with fluorescent streptavidin and $biRhoBAST_{12}$–NEAT1-1 with SpyRho. Scale bars, 10 µm.

**a**

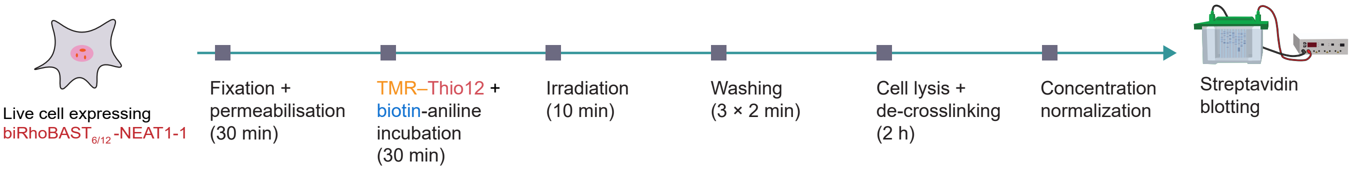


**b**

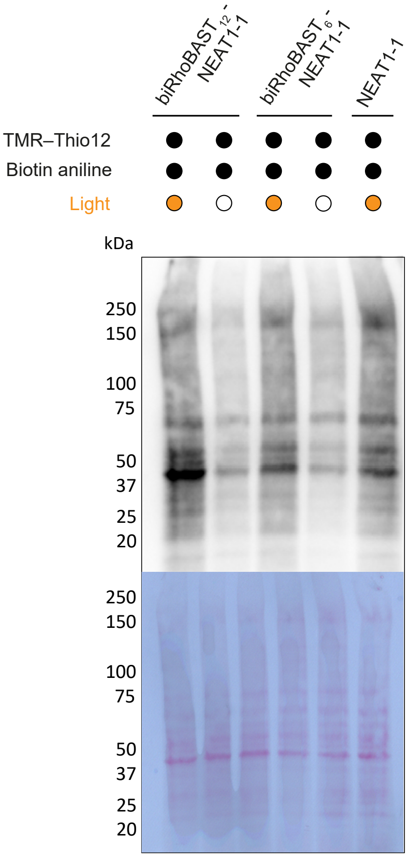


**Supplementary Figure 9 | Streptavidin blot analysis of RhoBAST-ID proximity labeling in mammalian cells expressing biRhoBAST tagged NEAT1-1. a,** Schematic representation of the workflow for RhoBAST-ID proximity labeling followed by cell lysis, de-crosslinking and streptavidin blot analysis. **b,** Streptavidin blot analysis of cells expressing biRhoBAST$_{12}$–NEAT1-1, biRhoBAST$_{6}$–NEAT1-1 or untagged NEAT1-1 under the indicated conditions. Ponceau S staining is shown as a loading control.

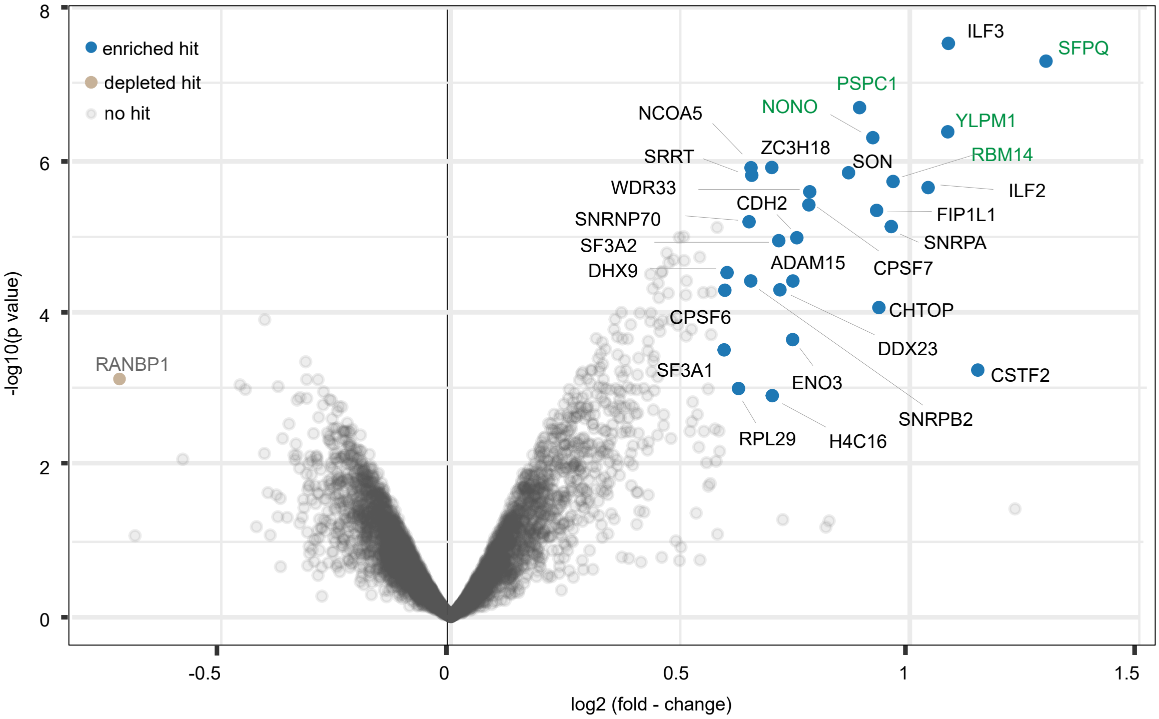


**Supplementary Figure 10 | RhoBAST-ID profiling of NEAT1-1 using the $biRhoBAST_6$ reporter.** Volcano plot of proteins quantified by LC–MS/MS comparing $biRhoBAST_6$–NEAT1-1 with untagged NEAT1-1 control cells. Proteins with limma-adjusted FDR ≤ 0.05 and $\log_2(\text{fold change}) \geq \log_2(1.5)$ were classified as enriched hits (blue), whereas proteins with limma-adjusted FDR ≤ 0.05 and $\log_2(\text{fold change}) \leq -\log_2(1.5)$ were classified as depleted hits (brown). Each point represents a quantified protein.

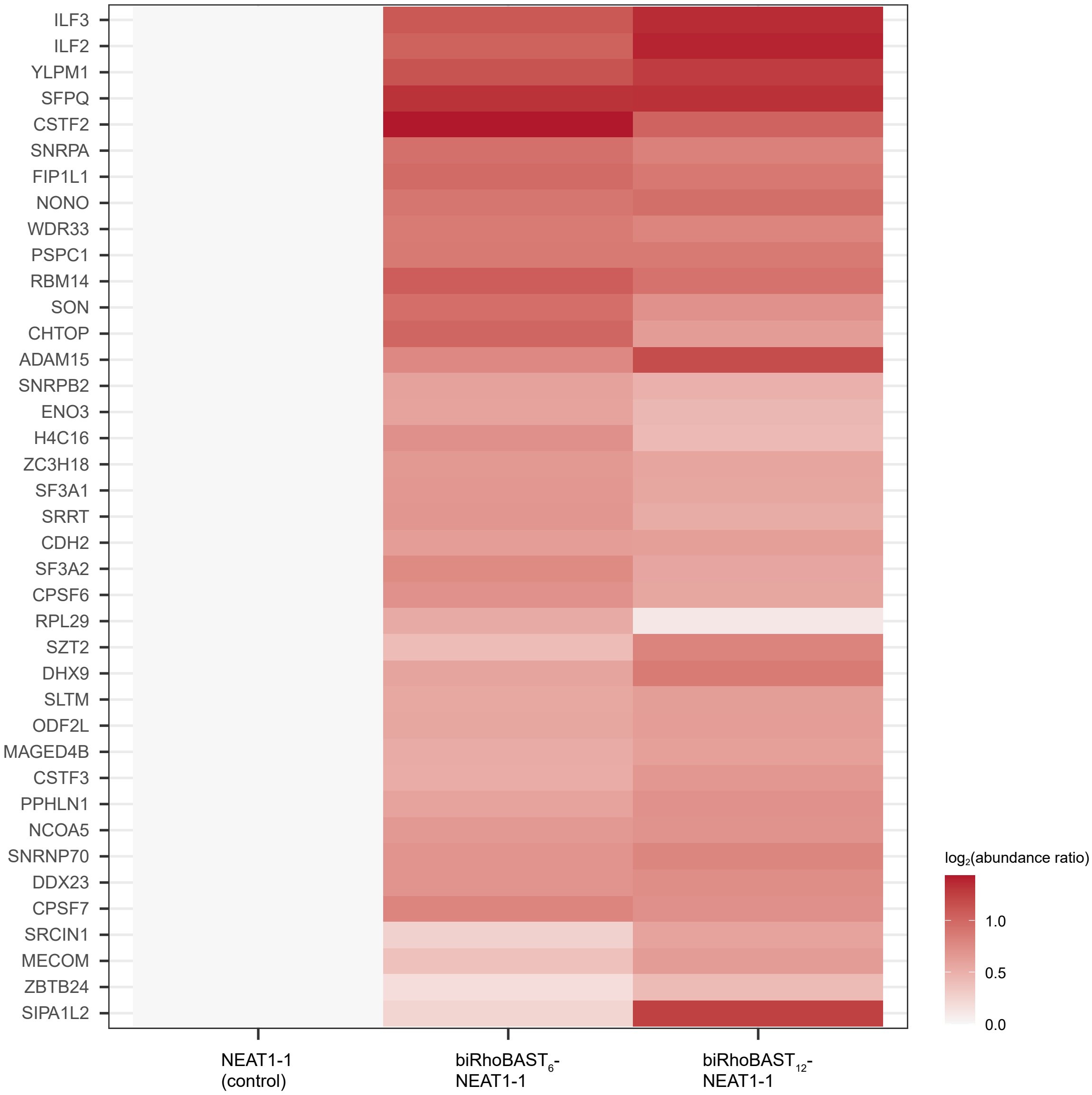


**Supplementary Figure 11 | Enrichment of NEAT1-1-proximal proteins.** Heat map showing the 39 proteins significantly enriched with the 6× or 12× biRhoBAST-tagged NEAT1-1 reporter relative to the untagged NEAT1-1 control (limma-adjusted FDR ≤ 0.05; fold change ≥ 1.5 in at least one comparison). Colors represent $\log_2$-transformed ratios of the median normalized protein abundance in each condition to the median abundance in the control (three biological replicates per condition).

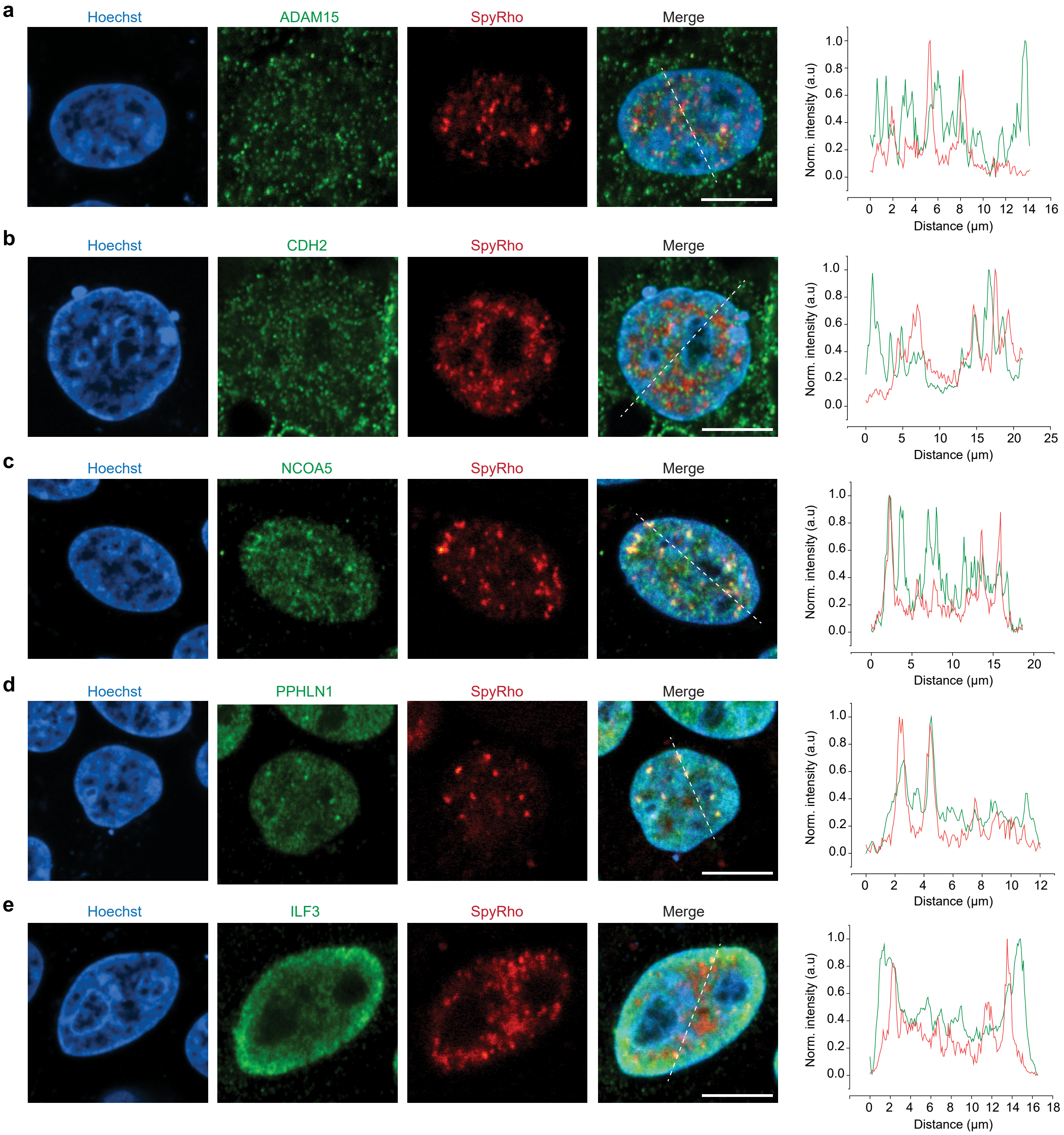



**Supplementary Figure 12 | Confocal imaging of candidate NEAT1-1-associated proteins identified by RhoBAST-ID. a–e,** Confocal imaging and corresponding plot profiles of HEK293T cells expressing $biRhoBAST_{12}$–NEAT1-1 following immunofluorescence staining for ADAM15 (**a**), CDH2 (**b**), NCOA5 (**c**), PPHLN1 (**d**) or ILF3 (**e**). $biRhoBAST_{12}$–NEAT1-1 was visualized with 50 nM SpyRho, and nuclei were stained with Hoechst 33342. Candidate proteins were detected using the corresponding primary antibodies and Alexa Fluor 488-conjugated secondary antibodies. Images are representative of at least three independent experiments. Scale bars, 10 µm.

### Uncropped Streptavidin Blots

**(Fig. 3b)**

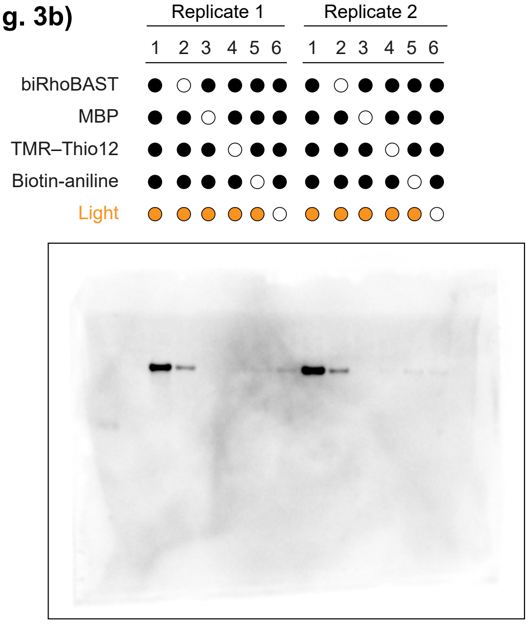


**(Fig. 3d)**

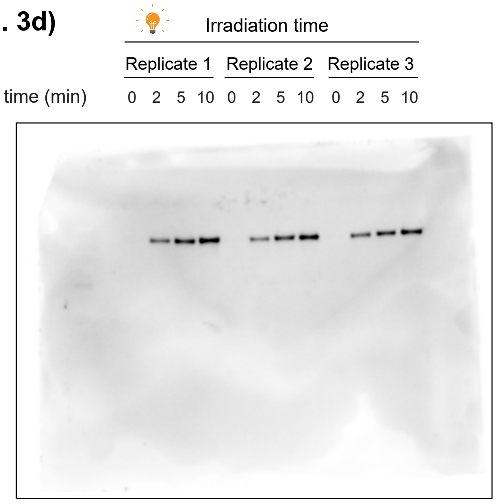


**(Fig. 3e)**

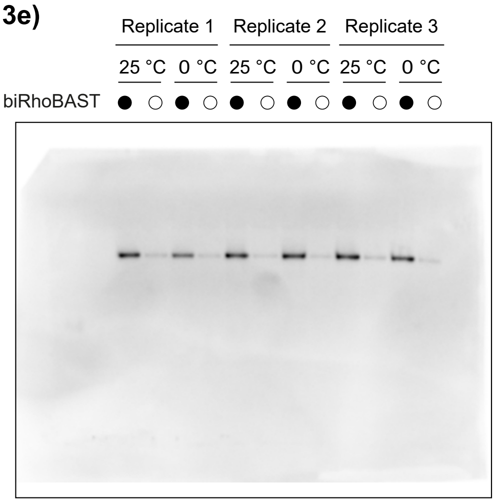


**(Fig. 3f)**

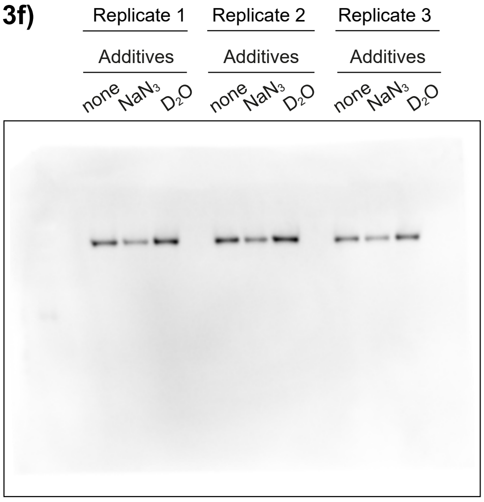


**(Fig. 3g)**

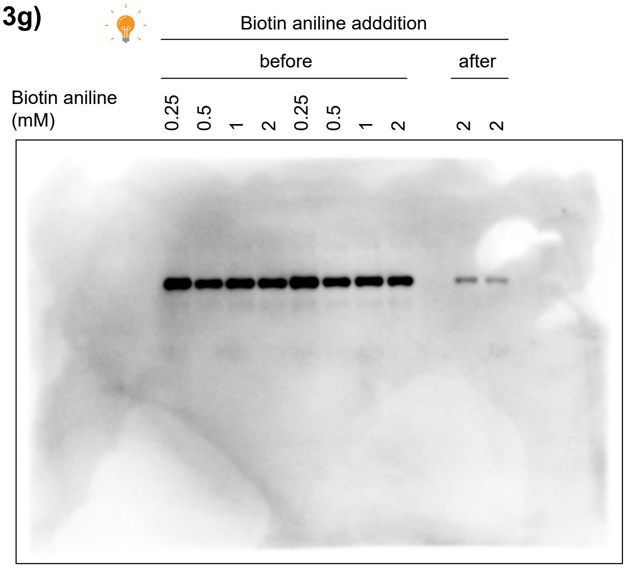

### Uncropped Streptavidin and Ponceau-Stained Blots

#### (Supplementary Fig. 4)

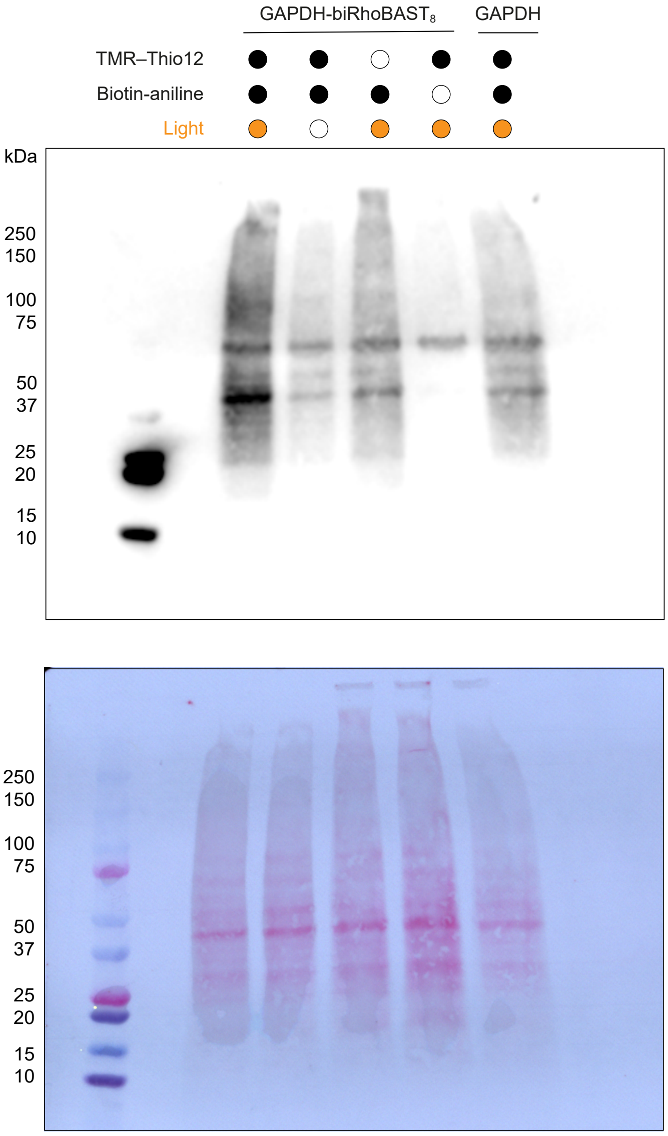


#### (Supplementary Fig. 9)

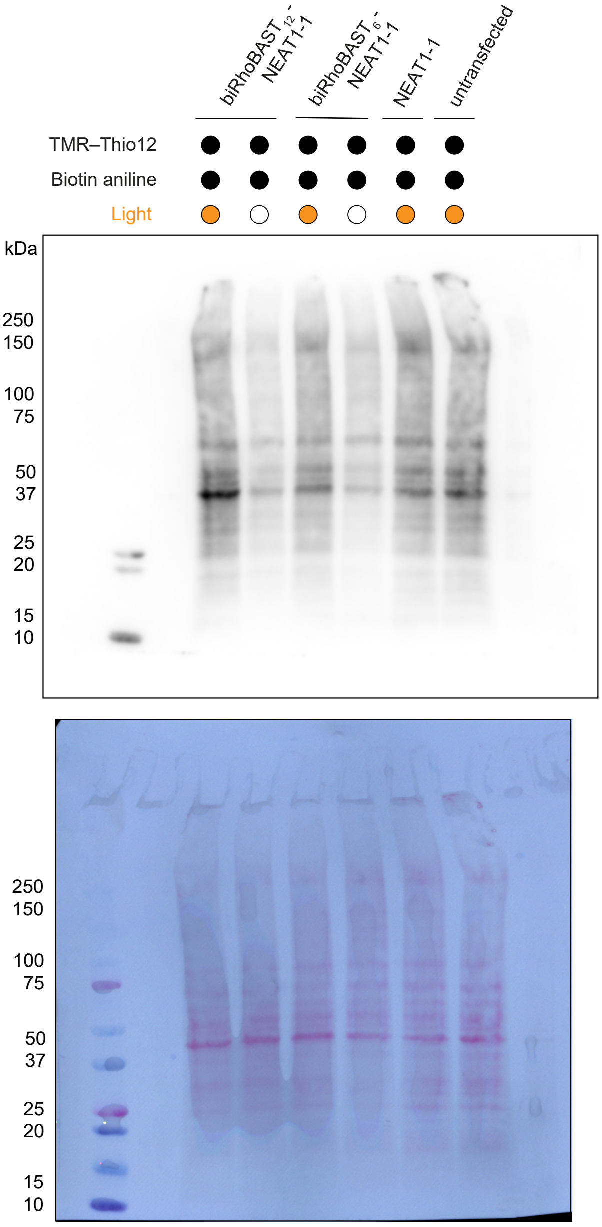

### Supplementary Tables

Supplementary Table 1. Photophysical Properties of rhodamines and the corresponding aptamer:dye complexes. Absorbance maxima ($\lambda_{abs}$), excitation wavelength ($\lambda_{ex}$), emission wavelength ($\lambda_{em}$), extinction coefficient ($\varepsilon$), fluorescence quantum yield ($\phi_F$), singlet oxygen quantum yield ($\phi_\Delta$) and singlet oxygen turn-on were measured in ASB at 25°C ([Thio12] = 2 µM [RhoBAST] = 20 µM, [TMR-NHBoc] = 2 µM [RhoBAST] = 4 µM, [TMR–Thio12] = 2 µM [biRhoBAST] = 2 µM). Fluorescence quantum yields were determined relative to TMR ($\Phi_F = 0.41$)[2] in ASB. Singlet oxygen quantum yields were determined relative to Rose Bengal ($\Phi_\Delta = 0.75$[1] in PBS) in ASB. Brightness was calculated as the product of $\varepsilon$ and $\Phi_F$. Equilibrium dissociation constants ($K_D$) were measured in ASB supplemented with 0.05% Tween 20 at 25°C using 50 nM, 1 nM and 80 pM for Thio12, TMR-NHBoc, and TMR–Thio12, respectively.

| | Free dye | | | | | | | Aptamer:dye complex | | | | | | | | | |
|---|---|---|---|---|---|---|---|---|---|---|---|---|---|---|---|---|---|
| Dye/<br>Property | $\lambda_{abs}$<br>[nm] | $\lambda_{ex}$<br>[nm] | $\lambda_{em}$<br>[nm] | $\varepsilon$<br>[$M^{-1}cm^{-1}$] | $\phi_F$ | $\varepsilon \times \phi_F$<br>[$M^{-1}cm^{-1}$] | $\phi_\Delta$ | $\lambda_{abs}$<br>[nm] | $\lambda_{ex}$<br>[nm] | $\lambda_{em}$<br>[nm] | $\varepsilon$<br>[$M^{-1}cm^{-1}$] | $\phi_F$ | $\varepsilon \times \phi_F$<br>[$M^{-1}cm^{-1}$] | $\phi_\Delta$ | Abs.<br>increase<br>[n-fold] | $^1O_2$<br>Turn-on<br>[n-fold] | $K_D$<br>[nM] |
| Thio12<br>(±RhoBAST) | 581 | 582 | 607 | 130000 | 0.27 | 35100 | 0.73 | 585 | 586 | 606 | 134000 | 0.30 | 40200 | 0.29 | 1.1 | - | 845 |
| TMR-NHBoc[3]<br>(±RhoBAST) | 553 | 553 | 582 | 57600 | 0.41 | 23600 | - | 565 | 565 | 589 | 65500 | 0.84 | 55000 | - | 1.7 | - | 17 |
| TMR–Thio12<br>(±biRhoBAST) | 535 | 556 | 604 | 50600 | - | - | 0.01[a]<br>0.04[b] | 572 | 573 | 605 | 65400 | - | - | 0.27[a]<br>0.34[b] | 3.7 | 58[a]<br>57[b] | 0.98 |

[a]irradiation at 564 nm, [b]irradiation at 582 nm.

### Supplementary Table 2. Important DNA sequences used in this study

| Name | DNA sequence |
| --- | --- |
| T7 promoter (T7P) | TAATACGACTCACTATA |
| double-stranded DNA template to transcribe biRhoBAST | TCTAATACGACTCACTATAGGATGTGGGAGGAACCTCCGCGAAAGCGGTGAAGGAGAGGCGCAAGGTTAACC<br>GCCTCAGGTTCCAGGAGGATTCGTCCTCCAAAGGCCTCCGCGAAAGCGGTGAAGGAGCGCCACAAGGTTAACT<br>GGCGCAGGCCTTACCCACAT<br><br>T7 promoter region underlined |
| biRhoBAST | AUGUGGGAGGAACCUCCGCGAAAGCGGUGAAGGAGAGGCGCAAGGUUAACCGCCUCAGGUUCCAGGAGG<br>AUUCGUCCUCCAAAGGCCUCCGCGAAAGCGGUGAAGGAGCGCCACAAGGUUAACUGGCGCAGGCCUUACC<br>CACAU |
| pAV-$biRhoBAST_6$ | ...AGTGCGGCCGCGATATCCTCAGGAGCATCGGAAGTGCCTCGCGGGAACGCGTGAAGGAGTCGGGCAAGGT<br>TAACCCCGACAGGCACTACTCGTCTACGGACGAGAGCTGCCTCCCGGTGACGGGTGAAGGAGCAGGGCAAGG<br>TTAACCCCTGCAGGCAGCACCGATGCTCCTGTGAGGCGTGACTGCACGGAGCTACCTCCCGGTGACGGGTGAA<br>GGAGGACGGCAAGGTTAACCCGTCCAGGTAGCAGTCAGCGAGAGCTGACAGTGCTCTCCGCGGGAGCGGTG<br>AAGGAGGGACGCAAGGTTAACCGTCCCAGAGCACACCGTGCAGTCAATCTCTAGTAAGCAGCCGGACAGCTCT<br>CGGGGCAACCCGTGAAGGAGGCCAGCAAGGTTAACCTGGCCAGAGCTGACCCATGGAGACATGGGAGTCACC<br>TCCCGTACGCGGGTGAAGGAGCAGCGCAAGGTTAACCGCTGCAGGTGACACCGGCTGCTTAACGTGAGTAGG<br>TATGTGGGAGGAACCTCCGCGAAAGCGGTGAAGGAGAGGCGCAAGGTTAACCGCCTCAGGTTCCAGGAGGA<br>TTCGTCCTCCAAAGGCCTCGGCGAGAGCCGTGAAGGAGCTGCGCAAGGTTAACCGCAGCAGGCCTTACCCACA<br>TACCCGGTCTGGAGGTGACGTCGGACCCATCTCGCCGGAAGGCGTGAAGGAGCGAGGCAAGGTTAACCCTCG<br>CAGGTGGGACCTAGCTGCGGCTAGGATCGGCCTCGCGGCGACGCGTGAAGGAGTCCGGCAAGGTTAACCCG<br>GACAGGCCGAACCGACGTCACATGCGTCCAGCTGGTGCAGGACTCACCTCGGGGAAACCCGTGAAGGAGAGG<br>CGCAAGGTTAACCGCCTCAGGTGAGAGCATCCGGGAGGATGCAGAGGCCTCGGATCCGTCCGTGAAGGAGCC<br>CAGCAAGGTTAACCTGGGCAGGCCTCACCTGCACCAGTCTAGGTACAGATATCCTCGAGCCG... |
| pcDNA5-FRT-NEAT1-1 | ...GATATCTGCAGAATTCGCCCTTAGTCCAGCCGGAGTTAGCGACAGGGAGGGATGCGCGCCTGGGTGTAGTT<br>GTGGGGGAGGAAGTGGCTAGCTCAGGGCTTCAGGGGATAGACAGGGAGAGGTGACTGAGTTAGATGAGAC<br>GAGGGGGCGGGCTGGGGGTGCGAGAAGGAAGCTTGGCAAGGAGACTAGGTCTAGGGGGACCACAGTGGGG<br>CAGGCTGCATGGAAAATATCCGCAGGGTCCCCCAGGCAGAACAGCCACGCTCCAGGCCAGGCTGTCCCTACTG<br>CCTGGTGGAGGGGGAACTTGACCTCTGGGAGGGCGCCGCTCTTGCATAGCTGAGCGAGCCCGGGTGCGCTGG<br>TCTGTGTGGAAGGAGGAAGGCAGGGAGAGGTAGAAGGGGTGGAGGAGTCAGGAGGAATAGGCCGCAGCAG<br>CCCTGGAAATGATCAGGAAGGCAGGCAGTGGGTGCAGGGCTGCAGGAGGGCCGGGAGGGCTAATCTTCAAC<br>TTGTCCATGCCAGCAGCCCCTTTTTTTCCAGACCAAGGGCTGTGAACCCGCCTGGGGATGAGGCCTGGTCTTGT<br>GGAACTGAACTTAGCTCGACGGGGCTGACCGCTCTGGCCCAGGGTGGTATGTAATTTTCGCTCGGCCTGGGAC<br>GGGGCCCAGGCCGGGCCCAGCCTGGTGGAGCGTCCAGGTCTGGGTGCGAAGCCAGGCCCCTGGGCGGAGGT<br>GAGGGGTGGTCTGAGGAGTGATGTGGAGTTAAGGCGCCATCCTCACCGGTGACTGGTGCGGCACCTAGCATG<br>TTTGACAGGCGGGGACTGCGAGGCACGCTGCTCGGGTGTTGGGGACAACATTGACCAACGCTTTATTTTCCAG<br>GTGGCAGTGCTCCTTTTGGACTTTTCTCTAGGTTTGGCGCTAAACTCTTCTTGTGAGCTCACTCCACCCCTTCTTC<br>CTCCCTTTAACTTATCCATTCACTTAAAACATTACCTGGTCATCTGGTAAGCCCGGGACAGTAAGCCGAGTGGCT<br>GTTGGAGTCGGTATTGTTGGTAATGGTGGAGGAAGAGAGGCCTTCCCGCTGAGGCTGGGGTGGGGCGGATC<br>GGTGTTGCTTGCCTGCAGAGAGGGTGGGGAGTGAATGTGCACCCTTGGGTGGGCCTGCAGCCATCCAGCTGA<br>AAGTTACAAAAATGCTTCATGGACCGTGGTTTGTTACTATAGTGTTCCTCATGGCGAGCAGATGGAACCGGGA<br>GACATGGAGTCCCTGGCCAGTGTGAGTCCTAGCATTGCAGGAGGGGAGACCCTGGAGGAGAGAGCCCGCCTC<br>AATTGATGCCTGCAGATTGAATTTCCAGAGGCTTAGGAGGAGGAAGTTCTCCAATGTTCTGTTTCCAGGCCTTG<br>CTCAGGAAGCCCTGTATTCAGGAGGCTACCATTTAAAGTTTGCAGATGAGCTTATGGGGGGCAATCTTAAAAA<br>GTCCACAGCAGATGCATCCGGCTCGAGGGGCCATCAGCTTTGAATAAATGCTTGTTCCAGAGCCCATGAATGC<br>CAGCAGGCACCCCTCCTTTCCTGGGGTAAAGGTTTTCAGATGCTGCATCTTCTAAATTGAGCCTCCGGTCATACT<br>AGTTTTGTGCTTGGAACCTTGCTTCAAGAAGATCCCTAAGCTGTAGAACATTTTAACGTTGATGCCACAACGCA<br>GATTGATGCCTTGTAGATGGAGCTTGCAAATGGAGCCCCGTGACCTCTCACCTACCCACCTGTTTGCCTGCCTTC |

| | |
| --- | --- |
| | TTGTGCGTTTCTCGGAGAAGTTCTTAGCCTGATGAAATAACTTGGGGCGTTGAAGAGCTGTTTAATTTTAAATG<br>CCTTAGACTGGGGATATATTAGAGGAAGCAGATTGTCAAATTAAGGGTGTCATTGTGTTGTGCTAAACGCTGG<br>GAGGGTACAAGTTGGTCATTCCTAAATCTGTGTGTGAGAAATGGCAGGTCTAGTTTGGGCATTGTGATTGCATT<br>GCAGATTACTAGGAGAAGGGAATGGTGGGTACACCGGTAGTGCTCTTTTGTTCTTGCTTCGTTTTTTTAAACTT<br>GAACTTTACTTCGTTAGATTTCAATACTTTCTTGGCATTCTAGTAAGAGGACCCTGAGGTGGGAGTTGTGGGGG<br>ACGGGGAGAAGGGGACAGCTTGGCACCGGTCCCGTGGGCGTTGCAGTGTGGGGGATGGGGGTATGCAGCTT<br>GGCACTGGTACTGGGAGGGATGAGGGTGAAGAAGGGGAGAGGGTTGGTTAGAGATACAGTGTGGGTGGTG<br>GGGGTGGTAGGAAATGCAGGTTGAAGGGAATTCTCTGGGGCTTTGGGGAATTTAGTGCGTGGGTGAGCCAA<br>GAAAATACTAATTAATAATAGTAAGTTGTTAGTGTTGGTTAAGTTGTTGCTTGGAAGTGAGAAGTTGCTTAGAA<br>ACTTTCCAAAGTGCTTAGAACTTTAAGTGCAAACAGACAAACTAACAAACAAAAATTGTTTTGCTTTGCTACAA<br>GGTGGGGAAGACTGAAGAAGTGTTAACTGAAAACAGGTGACACAGAGTCACCAGTTTTCCGAGAACCAAAGG<br>GAGGGGTGTGTGATGCCATCTCACAGGCAGGGGAAATGTCTTTACCAGCTTCCTCCTGGTGGCCAAGACAGCC<br>TGTTTCAGAGGGTTGTTTTGTTTGGGGTGTGGGTGTTATCAAGTGAATTAGTCACTTGAAAGATGGGCGTCAG<br>ACTTGCATACGCAGCAGATCAGCATCCTTCGCTGCCCCTTAGCAACTTAGGTGGTTGATTTGAAACTGTGAAGG<br>TGTGATTTTTTCAGGAGCTGGAAGTCTTAGAAAAGCCTTGTAAATGCCTATATTGTGGGCTTTTAACGTATTTAA<br>GGGACCACTTAAGACGAGATTAGATGGGCTCTTCTGGATTTGTTCCTCATTTGTCACAGGTGTCTTGTGATTGA<br>AAATCATGAGCGAAGTGAAATTGCATTGAATTTCAAGGGAATTTAGTATGTAAATCGTGCCTTAGAAACACATC<br>TGTTGTCTTTTCTGTGTTTGGTCGATATTAATAATGGCAAAATTTTTGCCTATCTAGTATCTTCAAATTGTAGTCT<br>TTGTAACAACCAAATAACCTTTTGTGGTCACTGTAAAATTAATATTTGGTAGACAGAATCCATGTACCTTTGCTA<br>AGGTTAGAATGAATAATTTATTGTATTTTTAATTTGAATGTTTGTGCTTTTTAAATGAGCCAAGACTAGAGGGG<br>AAACTATCACCTAAAATCAGTTTGGAAAACAAGACCTAAAAAGGGAAGGGGATGGGGATTGTGGGGAGAGA<br>GTGGGCGAGGTGCCTTTACTACATGTGTGATCTGAAAACCCTGCTTGGTTCTGAGCTGCGTCTATTGAATTGGT<br>AAAGTAATACCAATGGCTTTTTATCATTTCCTTCTTCCCTTTAAGTTTCACTTGAAATTTTAAAAATCATGGTTATT<br>TTTATCGTTGGGATCTTTCTGTCTTCTGGGTTCCATTTTTTAAATGTTTAAAAATATGTTGACATGGTAGTTCAGT<br>TCTTAACCAATGACTTGGGGATGATGCAAACAATTACTGTCGTTGGGATTTAGAGTGTATTAGTCACGCATGTA<br>TGGGGAAGTAGTCTCGGGTATGCTGTTGTGAAATTGAAACTGTAAAAGTAGATGGTTGAAAGTACTGGTATGT<br>TGCTCTGTATGGTAAGAACTAATTCTGTTACGTCATGTACATAATTACTAATCACTTTTCTTCCCCTTTACAGCAC<br>AAATAAAGTTTGAGTTCTAAACTCATTAGAATTGTTGTATTGCTATGTTACATTTCTCGACCCCTATCACATTGCC<br>TTCATAAGGGCGAATTCCAGCACACTGGCGGCCGTTACTAGTGGATCCGAGCTCGGTACC... |
| pcDNA5-FRT-$biRhoBAST_6$-NEAT1-1 | ...GATATCCTCAGGAGCATCGGAAGTGCCTCGCGGGAACGCGTGAAGGAGTCGGGCAAGGTTAACCCCGACA<br>GGCACTACTCGTCTACGGACGAGAGCTGCCTCCCGGTGACGGGTGAAGGAGCAGGGCAAGGTTAACCCCTGC<br>AGGCAGCACCGATGCTCCTGTGAGGCGTGACTGCACGGAGCTACCTCCCGGTGACGGGTGAAGGAGGACGGC<br>AAGGTTAACCCGTCCAGGTAGCAGTCAGCGAGAGCTGACAGTGCTCTCCGCGGGAGCGGTGAAGGAGGGAC<br>GCAAGGTTAACCGTCCCAGAGCACACCGTGCAGTCAATCTCTAGTAAGCAGCCGGACAGCTCTCGGGGCAACC<br>CGTGAAGGAGGCCAGCAAGGTTAACCTGGCCAGAGCTGACCCATGGAGACATGGGAGTCACCTCCCGTACGC<br>GGGTGAAGGAGCAGCGCAAGGTTAACCGCTGCAGGTGACACCGGCTGCTTAACGTGAGTAGGTATGTGGGA<br>GGAACCTCCGCGAAAGCGGTGAAGGAGAGGCGCAAGGTTAACCGCCTCAGGTTCCAGGAGGATTCGTCCTCC<br>AAAGGCCTCGGCGAGAGCCGTGAAGGAGCTGCGCAAGGTTAACCGCAGCAGGCCTTACCCACATACCCGGTC<br>TGGAGGTGACGTCGGACCCATCTCGCCGGAAGGCGTGAAGGAGCGAGGCAAGGTTAACCCTCGCAGGTGGG<br>ACCTAGCTGCGGCTAGGATCGGCCTCGCGGCGACGCGTGAAGGAGTCCGGCAAGGTTAACCCGGACAGGCCG<br>AACCGACGTCACATGCGTCCAGCTGGTGCAGGACTCACCTCGGGGAAACCCGTGAAGGAGAGGCGCAAGGTT<br>AACCGCCTCAGGTGAGAGCATCCGGGAGGATGCAGAGGCCTCGGATCCGTCCGTGAAGGAGCCCAGCAAGGT<br>TAACCTGGGCAGGCCTCACCTGCACCAGTCTAGGTACAGATATC-NEAT1-1... |
| pcDNA5-FRT-$biRhoBAST_{12}$-NEAT1-1 | ...GATATCCTCAGGAGCATCGGAAGTGCCTCGCGGGAACGCGTGAAGGAGTCGGGCAAGGTTAACCCCGACA<br>GGCACTACTCGTCTACGGACGAGAGCTGCCTCCCGGTGACGGGTGAAGGAGCAGGGCAAGGTTAACCCCTGC<br>AGGCAGCACCGATGCTCCTGTGAGGCGTGACTGCACGGAGCTACCTCCCGGTGACGGGTGAAGGAGGACGGC<br>AAGGTTAACCCGTCCAGGTAGCAGTCAGCGAGAGCTGACAGTGCTCTCCGCGGGAGCGGTGAAGGAGGGAC<br>GCAAGGTTAACCGTCCCAGAGCACACCGTGCAGTCAATCTCTAGTAAGCAGCCGGACAGCTCTCGGGGCAACC<br>CGTGAAGGAGGCCAGCAAGGTTAACCTGGCCAGAGCTGACCCATGGAGACATGGGAGTCACCTCCCGTACGC<br>GGGTGAAGGAGCAGCGCAAGGTTAACCGCTGCAGGTGACACCGGCTGCTTAACGTGAGTAGGTATGTGGGA<br>GGAACCTCCGCGAAAGCGGTGAAGGAGAGGCGCAAGGTTAACCGCCTCAGGTTCCAGGAGGATTCGTCCTCC<br>AAAGGCCTCGGCGAGAGCCGTGAAGGAGCTGCGCAAGGTTAACCGCAGCAGGCCTTACCCACATACCCGGTC |

| | |
|---|---|
| | TGGAGGTGACGTCGGACCCATCTCGCCGGAAGGCGTGAAGGAGCGAGGCAAGGTTAACCCTCGCAGGTGGG<br>ACCTAGCTGCGGCTAGGATCGGCCTCGCGGCGACGCGTGAAGGAGTCCGGCAAGGTTAACCCGGACAGGCCG<br>AACCGACGTCACATGCGTCCAGCTGGTGCAGGACTCACCTCGGGGAAACCCGTGAAGGAGAGGCGCAAGGTT<br>AACCGCCTCAGGTGAGAGCATCCGGGAGGATGCAGAGGCCTCGGATCCGTCCGTGAAGGAGCCCAGCAAGGT<br>TAACCTGGGCAGGCCTCACCTGCACCAGTCTAGGTACAGATATCCTCAGGAGCATCGGAAGTGCCTCGCGGGA<br>ACGCGTGAAGGAGTCGGGCAAGGTTAACCCCGACAGGCACTACTCGTCTACGGACGAGAGCTGCCTCCCGGT<br>GACGGGTGAAGGAGCAGGGCAAGGTTAACCCCTGCAGGCAGCACCGATGCTCCTGTGAGGCGTGACTGCACG<br>GAGCTACCTCCCGGTGACGGGTGAAGGAGGACGGCAAGGTTAACCCGTCCAGGTAGCAGTCAGCGAGAGCT<br>GACAGTGCTCTCCGCGGGAGCGGTGAAGGAGGGACGCAAGGTTAACCGTCCCAGAGCACACCGTGCAGTCAA<br>TCTCTAGTAAGCAGCCGGACAGCTCTCGGGGCAACCCGTGAAGGAGGCCAGCAAGGTTAACCTGGCCAGAGC<br>TGACCCATGGAGACATGGGAGTCACCTCCCGTACGCGGGTGAAGGAGCAGCGCAAGGTTAACCGCTGCAGGT<br>GACACCGGCTGCTTAACGTGAGTAGGTATGTGGGAGGAACCTCCGCGAAAGCGGTGAAGGAGAGGCGCAAG<br>GTTAACCGCCTCAGGTTCCAGGAGGATTCGTCCTCCAAAGGCCTCGGCGAGAGCCGTGAAGGAGCTGCGCAA<br>GGTTAACCGCAGCAGGCCTTACCCACATACCCGGTCTGGAGGTGACGTCGGACCCATCTCGCCGGAAGGCGTG<br>AAGGAGCGAGGCAAGGTTAACCCTCGCAGGTGGGACCTAGCTGCGGCTAGGATCGGCCTCGCGGCGACGCGT<br>GAAGGAGTCCGGCAAGGTTAACCCGGACAGGCCGAACCGACGTCACATGCGTCCAGCTGGTGCAGGACTCAC<br>CTCGGGGAAACCCGTGAAGGAGAGGCGCAAGGTTAACCGCCTCAGGTGAGAGCATCCGGGAGGATGCAGAG<br>GCCTCGGATCCGTCCGTGAAGGAGCCCAGCAAGGTTAACCTGGGCAGGCCTCACCTGCACCAGTCTAGGTACA<br>GATATC-NEAT1-1… |

Supplementary Table 3. Summary of antibodies used in this study

| Antibody | Source | Company | Catalog Number | Dilution Factor |
| --- | --- | --- | --- | --- |
| Anti-NONO | Rabbit | Sigma Aldrich | N8789 | 1:500 |
| Anti-PSPC1 | Rabbit | Proteintech | 16714-1-AP | 1:50 |
| Anti-Coilin | Mouse | Sigma Aldrich | S4045 | 1:500 |
| Anti-NCOA5 | Rabbit | Proteintech | 20175-1-AP | 1:500 |
| Anti-PPHLN1 | Rabbit | Proteintech | 30437-1-AP | 1:500 |
| Anti-ADAM15 | Rabbit | Proteintech | 27124-1-AP | 1:200 |
| Anti-CDH2 | Rabbit | Proteintech | 22018-1-AP | 1:500 |
| Anti-ILF3 | Rabbit | Proteintech | 19887-1-AP | 1:500 |
| Anti- Mouse IgG Alexa488 | Goat | Thermo Fisher | A28175 | 1:500 |
| Anti- Rabbit IgG Alexa488 | Goat | Thermo Fisher | A11008 | 1:1000 |

Supplementary Table 4. Acquisition and processing settings for confocal, gated STED, tauSTED and tauSTED Xtend imaging.

| | Confocal | Gated STED | tauSTED | | tauSTED Xtend | | |
| --- | --- | --- | --- | --- | --- | --- | --- |
| | Excitation Laser Power | Depletion Laser Power | τ-Strength | Denoise | Strength | Smooth | Low Intensity |
| Neat1-1<br>-12xbiRhoBAST:<br>SpyRho[a]-Alexa Fluor 488 | 5% | 5% | 50 | 0 | 5 | 0 | 100 |
| Neat1-1<br>-12xbiRhoBAST:<br>SpyRho[a]-SpyRho | 30% | 5% | 50 | 0 | 5 | 0 | 100 |
| Neat1-1<br>-12xbiRhoBAST:<br>SpyRho[b]-Alexa Fluor 488 | 5% | 5% | 50 | 0 | 5 | 0 | 100 |
| Neat1-1<br>-12xbiRhoBAST:<br>SpyRho[b]-SpyRho | 30% | 5% | 50 | 0 | 5 | 0 | 100 |
| Neat1-1<br>-12xbiRhoBAST:<br>SpyRho[c]-Alexa Fluor 488 | 5% | 30% | 50 | 0 | 5 | 0 | 100 |
| Neat1-1<br>-12xbiRhoBAST:<br>SpyRho[c]-SpyRho | 30% | 30% | 50 | 0 | 5 | 0 | 100 |

[a]immunofluorescence staining of NCOA5; [b]immunofluorescence staining of PPHLN1; [c]immunofluorescence staining of NONO

### Supplementary Note 1

#### Chemical Synthesis

All commercial reagents were purchased from suppliers Sigma-Aldrich, ABCR, Acros and TCI and used without further purification. Thio12-NHS was purchased from ATTO-Tec GmbH (Siegen, Germany). Silica column chromatography was performed using silica gel (high-quality, pore size 60 Å, 40-63 µm particle size) purchased from Sigma-Aldrich. All dyes were purified *via* reverse phase (RP) High Performance Liquid Chromatography (HPLC) before used in experiments. HPLC was performed on an AGILENT 1100 Series HPLC system equipped with a multi wavelength detector using a Phenomenex Luna 5 µm C-18(2) 100 Å (250 x 21.2 mm) column. All purification runs were carried out with a constant flow rate of 5 ml/min using mixtures of water and acetonitrile (containing 0.1% TFA each) as solvent system. Appropriate fractions were freeze-dried using a lyophilizer Alpha 2-4 LDplus (Christ).

Nuclear Magnetic Resonance Spectroscopy (NMR) spectra were recorded on Varian Mercury Plus 300 or Mercury Plus 500 systems. Deuterated solvents were purchased from Euriso-Top. Chemical shifts ($\delta$) are given in ppm (with respect to tetramethylsilane) and coupling constants ($J$) in Hz. All recorded $^{1}H$ and $^{13}C$ spectra were referenced to the the $^{1}H$ or $^{13}C$ signal of the deuterated solvent.

High resolution mass spectra (HR-MS) were measured on a Bruker micrOTOF QII-ESI system using sodium formiate as internal calibrant. The reported mass to charge ratios (m/z) refer to the isotopic peak with the highest intensity.

#### TMR-$PEG_2$-Boc

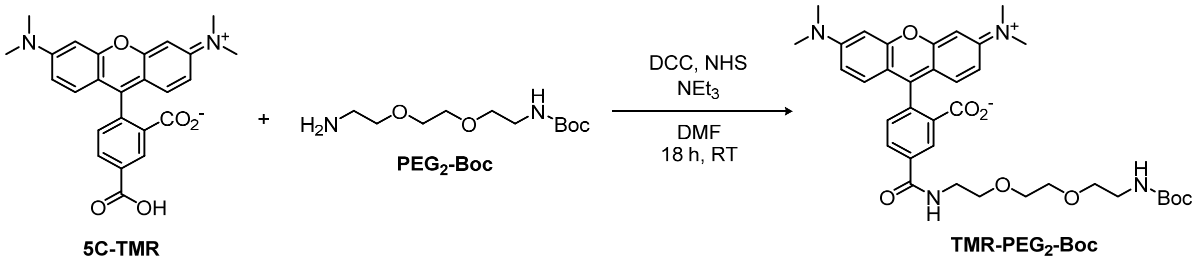


To a solution of 5-carboxytetramethylrhodamine (5C-TMR, 202 mg, 469 µmol, 1.00 equiv) in DMF (1 mL) was added a solution of DCC (116 mg, 563 µmol, 1.20 eq) in DMF (500 µL), followed by a solution of NHS (64.8 mg, 563 µmol, 1.20 eq) in DMF (500 µL). The reaction mixture was stirred at room temperature for 18 h. A solution of $NEt_3$ (78 µL, 563 µmol, 1.20 eq) in DMF (500 µL) was then added, followed by a solution of $PEG_2$-Boc (140 mg, 563 µmol, 1.20 eq) in DMF (500 µL). The reaction mixture was stirred at room temperature for an 1 h. The solvent was removed under reduced pressure, and the crude product was purified by silica gel column chromatography ($CHCl_3$/MeOH/$H_2O$ = 77.5:20:2.5, v/v/v) to afford TMR-$PEG_2$-Boc as a dark violet solid (163 mg, 52%).

MS (HR-ESI, pos.): meas. $m/z$ = 661.3239; calc. $m/z$ = 661.3232 for $C_{36}H_{45}N_4O_8$ $[M+H]^+$.

### TMR-$PEG_2$

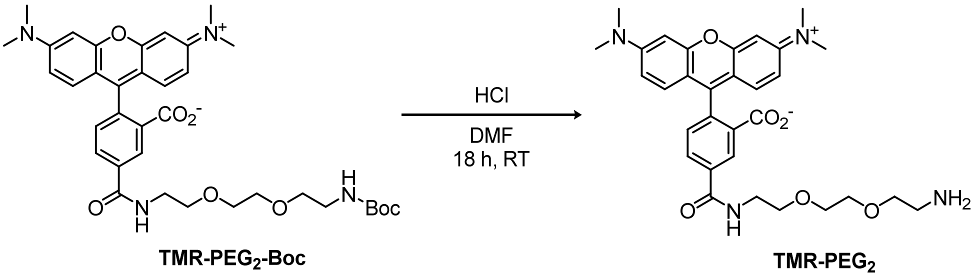


To a solution of TMR-$PEG_2$-Boc (85 mg, 129 µmol) in DMF (5 mL) in a reaction vessel was added a solution of HCl (4 M in dioxane, 3.10 mL). The reaction mixture was stirred overnight at room temperature. The solvent was removed under reduced pressure and the crude product was purified by C18-modified silica gel column chromatography (ACN (0.1% TFA):water (0.1% TFA) ;10:90 to 70:30 v/v), to give TFA salt of TMR-$PEG_2$ as a dark violet solid (67.2 mg, 77%).

$^1$H-NMR ($CD_3OD$, 300 MHz) δ 8.78 (s, 1H), 8.27 (d, $J$ = 7.4 Hz, 1H), 7.53 (d, $J$ = 7.6 Hz, 1H), 7.21 – 6.85 (m, 6H), 3.73 (s, 10H), 3.28 (s, 12H), 3.14 (s, 2H) ppm.

$^{13}$C-NMR ($CD_3OD$, 75 MHz) δ 168.43, 167.42, 160.55, 159.00, 158.90, 138.13, 137.60, 134.71, 132.92, 132.31, 131.91, 131.29, 115.53, 114.68, 97.47, 71.39, 71.37, 70.55, 67.88, 41.01, 40.93, 40.66.

MS (HR-ESI, pos.): meas. $m/z$ = 561.2712; calc. $m/z$ = 561.2707 for $C_{31}H_{37}N_4O_6$ $[M+H]^+$.

### TMR–Thio12

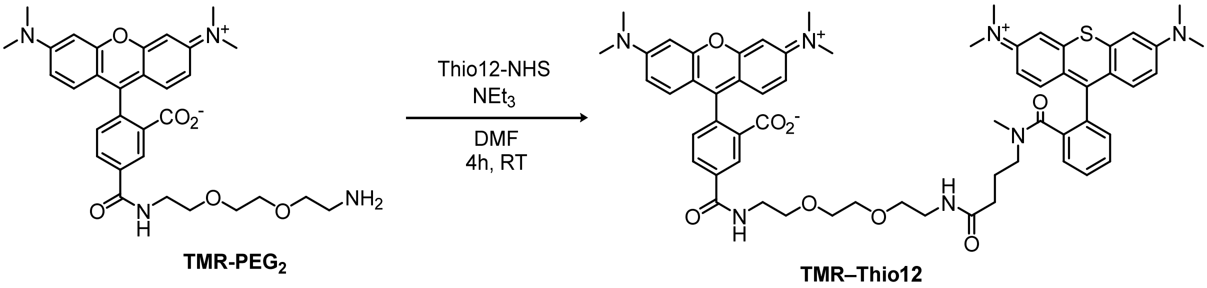


To a solution of TMR-$PEG_2$ (1.06 mg, 1.57 µmol, 1.10 eq) and Atto-Thio12-NHS-ester (1.00 mg, 1.43 µmol, 1.00 eq) in dry DMF (150 µL) in a reaction vessel was added a solution of $NEt_3$ (0.6 µL, 4.29 µmol, 3.00 eq) in dry DMF (50 µL). The reaction mixture was stirred for 4 h at room temperature. The crude product was purified by reverse-phase silica C18 HPLC (ACN (0.1% TFA):water (0.1% TFA)), to give TMR–Thio12 as a dark red solid (1.15 mg, 69%).

MS (HR-ESI, pos.): meas. $m/z$ = 522.7365; calc. $m/z$ = 522.7380 for $C_{60}H_{67}N_7O_8S^+$ $[M+H]^{2+}$.

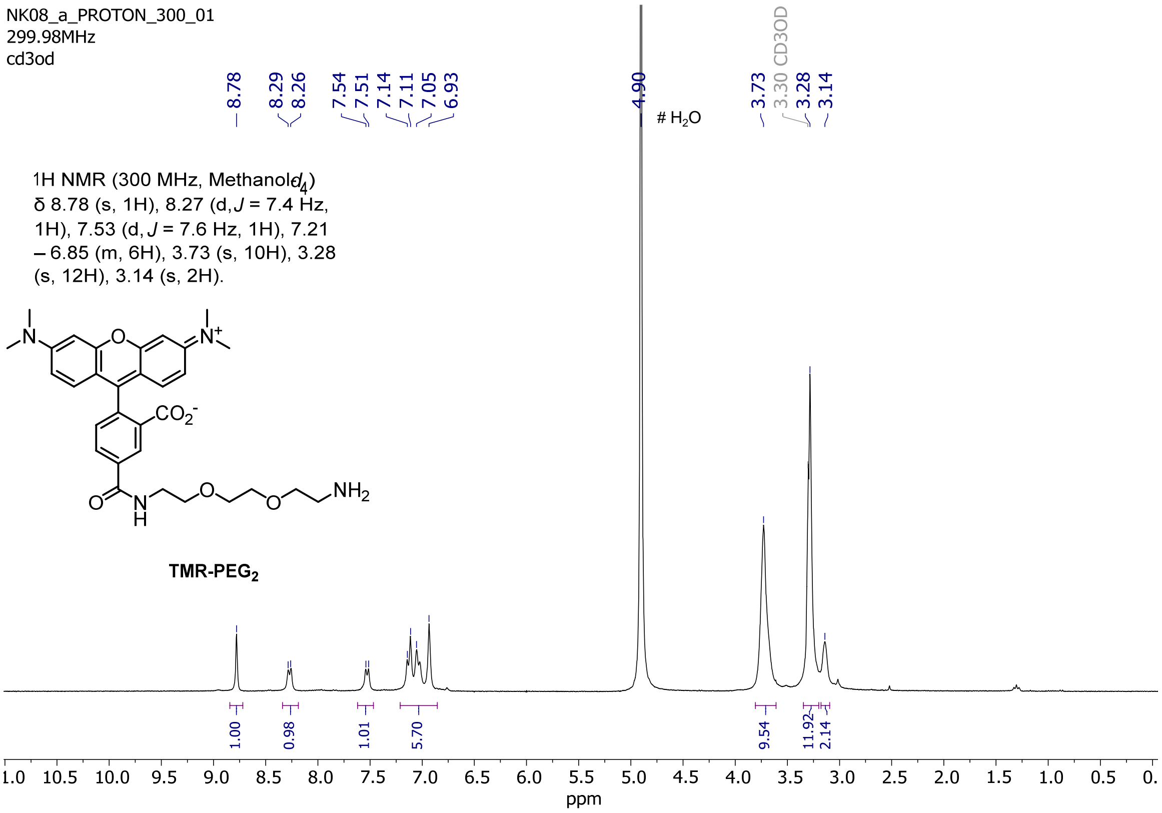

NK08_a_PROTON_300_01
299.98MHz
cd3od
8.78
8.29
8.26
7.54
7.51
7.14
7.11
7.05
6.93
4.90
# $H_2O$
3.73
3.30 CD3OD
3.28
3.14
$^1$H NMR (300 MHz, Methanol-$d_4$) δ 8.78 (s, 1H), 8.27 (d, $J$ = 7.4 Hz, 1H), 7.53 (d, $J$ = 7.6 Hz, 1H), 7.21 – 6.85 (m, 6H), 3.73 (s, 10H), 3.28 (s, 12H), 3.14 (s, 2H).
N
O
$N^+$
$CO_2^-$
O
N
H
O
O
$NH_2$
**TMR-PEG$_2$**
1.00
0.98
1.01
5.70
9.54
11.92
2.14
1.0 10.5 10.0 9.5 9.0 8.5 8.0 7.5 7.0 6.5 6.0 5.5 5.0 4.5 4.0 3.5 3.0 2.5 2.0 1.5 1.0 0.5 0.
ppm


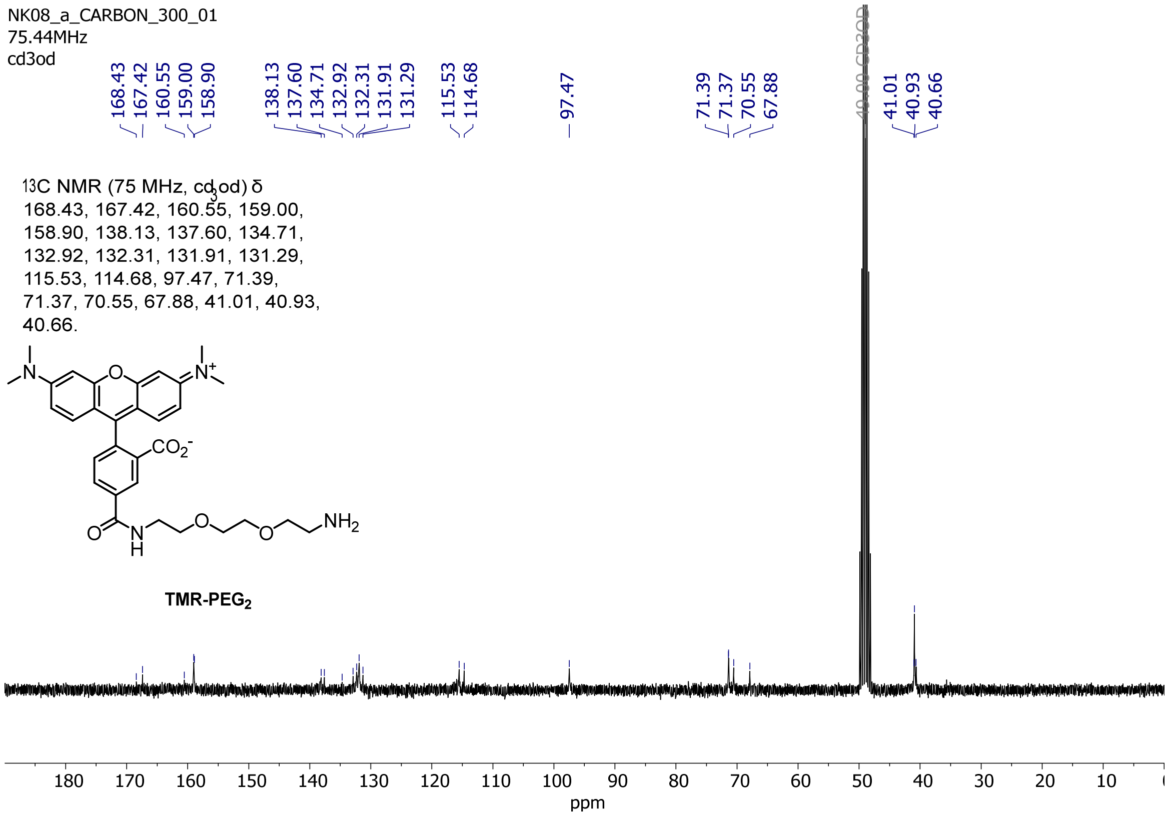

NK08_a_CARBON_300_01
75.44MHz
cd3od
168.43
167.42
160.55
159.00
158.90
138.13
137.60
134.71
132.92
132.31
131.91
131.29
115.53
114.68
97.47
71.39
71.37
70.55
67.88
49.00 CD3OD
41.01
40.93
40.66
$^{13}$C NMR (75 MHz, $cd_3od$) δ 168.43, 167.42, 160.55, 159.00, 158.90, 138.13, 137.60, 134.71, 132.92, 132.31, 131.91, 131.29, 115.53, 114.68, 97.47, 71.39, 71.37, 70.55, 67.88, 41.01, 40.93, 40.66.
N
O
$N^+$
$CO_2^-$
O
N
H
O
O
$NH_2$
**TMR-PEG$_2$**
180 170 160 150 140 130 120 110 100 90 80 70 60 50 40 30 20 10
ppm
